# Neutrophil homeostasis is defined by spatial organization and tissue-specific kinetics

**DOI:** 10.64898/2026.12.01.770505

**Authors:** E. Lake Potter, Rose M. Dever, Ariel Bohner, Bianca Nagata, Manasi Gadkari, Noriko Sato, So Gun Hong, Andrea J. Radtke, Michelle Makiya, Peter L. Choyke, Shikha Sharma, Amy D. Klion, Mariana J. Kaplan, Cynthia E. Dunbar, Derron A. Alves, Davide Randazzo, Mario Roederer, Martin Meier-Schellersheim, Luis M. Franco

## Abstract

Neutrophils are central to immunity, yet their steady-state localization and trafficking kinetics remain incompletely defined. We quantified neutrophil kinetics and tissue localization in rhesus macaques using ^89^Zr-oxine PET/CT, serial intravascular staining, flow cytometry, multiplexed confocal microscopy, and mathematical modeling. Neutrophils preferentially localize to liver, spleen, and bone marrow, with minimal lung accumulation. They are predominantly intravascular in liver, spleen, and lungs but largely extravascular in bone marrow and lymph nodes. Extravascular neutrophils occupy distinct anatomical niches. Modeling of *in vivo*-labeled neutrophils revealed a short circulating half-life and biphasic blood disappearance, which can be explained by a circulating population exchanging with marginated tissue pools. Neutrophil trafficking is organ-specific, with lungs acting as a pass-through compartment and variable intra- and extravascular proportions and residence times in the liver, spleen, and bone marrow. These findings establish primate neutrophil homeostasis as a dynamic and compartmentalized process, with tissue-specific localization, residence times, and trafficking kinetics.

## Introduction

A fundamental feature of immunity is the ability of leukocytes to circulate, localize to specific anatomical sites, and spatially organize within tissues to facilitate cellular interactions. Neutrophils, the most abundant leukocytes in the peripheral blood of humans and non-human primates (NHP), depend on these processes to function as first responders at sites of inflammation or pathogen entry (Abbas et al., 2021, Aroca-Crevillen et al., 2024) and to engage in biologically important interactions with cellular components of adaptive immunity, including B cells (Puga et al., 2012, Gawish et al., 2022), Th17 T cells (Minns et al., 2021, Pelletier et al., 2010), and memory T cells (Polak et al., 2019, Vono et al., 2017).

Historically, neutrophils were regarded as a highly homogeneous cell population whose functions were limited to inflammatory signaling and pathogen elimination through phagocytosis, the release of cytotoxic granule contents, and the formation of neutrophil extracellular traps (Rosales, 2018). They were also considered transcriptionally quiescent cells with limited roles in tissue homeostasis. Over the past two decades, however, these paradigms have been fundamentally revised by studies demonstrating that neutrophils are highly transcriptionally active (Zhang et al., 2004, Newburger et al., 2000, Gupta et al., 2020), reactive to environmental cues (Franco et al., 2019, Montaldo et al., 2022), and phenotypically and functionally heterogeneous (Wigerblad et al., 2022, Grieshaber-Bouyer et al., 2021, Xie et al., 2020). In addition to their established roles in host defense, neutrophils are now recognized as important regulators of tissue homeostasis in healthy organs (Casanova-Acebes et al., 2018). Given their central role in immunity and the expanding spectrum of their biological functions, a quantitative understanding of neutrophil tissue distribution, anatomical localization, and trafficking kinetics is essential for understanding both physiologic immune surveillance and disease pathogenesis.

Several methods have been used to study neutrophil localization and kinetics. Direct visualization of neutrophils in tissue sections by immunohistochemistry or immunofluorescence has been possible for decades (Simpson and Ross, 1972). This method has been applied extensively to the study of neutrophil infiltration in pathologic conditions like inflammatory or infectious diseases. More recently, immunofluorescence microscopy led to the important finding that mouse neutrophils also infiltrate multiple tissues (with the important exceptions of brain and gonads) at homeostasis (Casanova-Acebes et al., 2018). Limitations of static histology include the lack of kinetic information (where a neutrophil has been previously or how long it has been present in a tissue) and the inability to accurately quantify or model organ-level data.

Intravital microscopy has enabled direct study of neutrophil kinetics in living tissues and has revealed important features of neutrophil behavior, including coordinated swarming during wound healing, directional chemotaxis during extravasation, and the ability to return to circulation after performing specific tasks in the parenchyma, like the removal of damaged vessels in models of sterile injury (Lämmermann et al., 2013, Girbl et al., 2018, Wang et al., 2017). However, intravital microscopy is restricted to small fields of view and relatively short observation periods, and nearly all studies have been performed in rodent models.

In humans, neutrophils labeled *ex vivo* with ^111^In-tropolonate or ^99m^Tc-hexamethylpropyleneamine oxime (HMPAO) have been tracked *in vivo* using single-photon emission computed tomography (SPECT) (Ruparelia et al., 2011, Tregay et al., 2019). Major limitations of SPECT include low spatial resolution and (Yang et al., 2025). Moreover, the absence of co-registered anatomical imaging, such as computed tomography (CT), has limited precise localization of neutrophil signal in these studies.

Important quantitative information about human neutrophils has been obtained in carefully performed and analyzed experiments with deuterium-labeled water, leading to the current best estimate of 18.5 hours for the circulating half-life (Lahoz-Beneytez et al., 2016). However, deuterium labels DNA only in dividing cells. Since terminally differentiated circulating neutrophils are not believed to divide, only neutrophil precursors in the bone marrow are labeled and interrogated. This complicates modeling, as the time between the last cell division in the marrow and the appearance of a neutrophil in the circulation is an open parameter that must be estimated. In fact, depending on the model, the estimated circulating half-life of human neutrophils from the existing deuterium labeling data could be as short as 3 hours (Lahoz-Beneytez et al., 2016). Direct measurements by labeling circulating neutrophils rather than bone marrow precursors have not been previously performed.

As a result of the above methodological limitations, fundamental quantitative questions about neutrophil homeostasis in humans and other primates remain unsolved. What is the tissue distribution of neutrophils at homeostasis? What proportion of neutrophils are extravascular? Where in tissues are extravascular neutrophils localized? How rapidly do neutrophils exchange between circulating and tissue pools, and do these kinetics differ among organs? Resolving these questions is increasingly important as the recognized physiological functions of neutrophils continue to expand.

Two recent methodological advances provide complementary opportunities to address these important questions. The first is the development of cell radiolabeling techniques for positron emission tomography (PET) based on zirconium-89-oxine (^89^Zr-oxine), which offers high sensitivity and minimal cellular toxicity, and has been effectively used to track other myeloid cells *in vivo* (Hong et al., 2020, Asiedu et al., 2017, Sato et al., 2015, Koyasu et al., 2025). The second is serial intravascular staining (SIVS), which involves serial infusions of fluorescently labeled antibodies to mark cells present in the vasculature at defined time points, allowing their subsequent localization and trafficking history to be assessed by flow cytometry or fluorescence imaging (Potter et al., 2021). SIVS has been applied to the study of lymphocyte and NK cell trafficking kinetics in rhesus macaques (Potter et al., 2021, Mortlock et al., 2021), and of dendritic cells in mice (Huang and Gerner, 2026). Individual SIVS infusions, or combinations of infusions, can address distinct aspects of cell localization and trafficking (**Figure S1**). For example, a single intravascular stain administered 5 minutes before necropsy distinguishes intravascular cells (labeled) from cells that are extravascular or otherwise inaccessible to the injected antibody (unlabeled). This short interval permits efficient intravascular labeling while minimizing redistribution between vascular and tissue compartments (**Figure S1A**)(Anderson et al., 2012, Potter et al., 2021). When an earlier infusion is considered together with the terminal 5-minute stain, the combination of labels records intravascular accessibility at two time points and can therefore reveal intervening trafficking events. Thus, serial labeling patterns distinguish cells that remained within a compartment from those that moved between vascular and intravascular compartments, and additional infusions can further constrain the timing of these transitions (**Figure S1B**). Finally, an individual infusion administered earlier than 5 minutes before necropsy can be used to quantify the loss of cells from the circulation over time, providing a measure of decay kinetics that relies on direct labeling of circulating cells and is independent of subsequent SIVS labels (**Figure S1C**).

Here, we combined ^89^Zr-oxine PET/CT imaging, SIVS-based localization and trafficking measurements, blood and tissue flow cytometry, multiplexed confocal microscopy, and mathematical modeling, to define neutrophil trafficking and localization quantitatively in rhesus macaques. This multimodal approach revealed that neutrophil homeostasis in primates is dynamic and compartmentalized, with preferential accumulation in liver, spleen, and bone marrow; rare but anatomically organized extravascular populations; and organ-specific trafficking patterns. By integrating whole-body, cellular, spatial, and kinetic measurements, this strategy provides a quantitative view of neutrophil homeostasis that would not be accessible through static histology, conventional flow cytometry, or whole-body imaging alone.

## Results

### Rhesus neutrophils preferentially localize to the spleen, liver, and bone marrow

We first studied the migration pattern of reinfused circulating neutrophils by serial PET/CT. For this, we performed ^89^Zr-oxine *ex vivo* cell labeling, which offers the advantages of high sensitivity and minimal toxicity to hematopoietic cells (Hong et al., 2020, Asiedu et al., 2017, Sato et al., 2015, Koyasu et al., 2025). Purified neutrophils from three unrelated adult healthy rhesus macaques were labeled with ^89^Zr-oxine at 22.3 ± 5.0 kBq/10^6^ cells. Radiolabeling did not significantly affect neutrophil viability (**Figure 1A)**, phagocytic capacity (**Figure 1B)**, or functional response to a chemotactic stimulus (**Figure 1C**). Labeled neutrophils were reinfused (0.96-2.97 MBq/57.5-114.5 x 10^6^ cells; 8.1 ± 1.1 x 10^6^ cells/kg; 184.8 ± 62.2 kBq/kg) and PET/CT imaging was performed immediately and at 1 hour, 2 hours, 1 day, and 2 days after reinfusion (**Figure 1D)**. Deferoxamine was continuously infused throughout the 2-day imaging period to chelate ^89^Zr released from dead or dying neutrophils, promote its renal excretion, and minimize accumulation of free ^89^Zr in bone (Asiedu et al., 2017, Sato et al., 2020).

**Figure 1.**
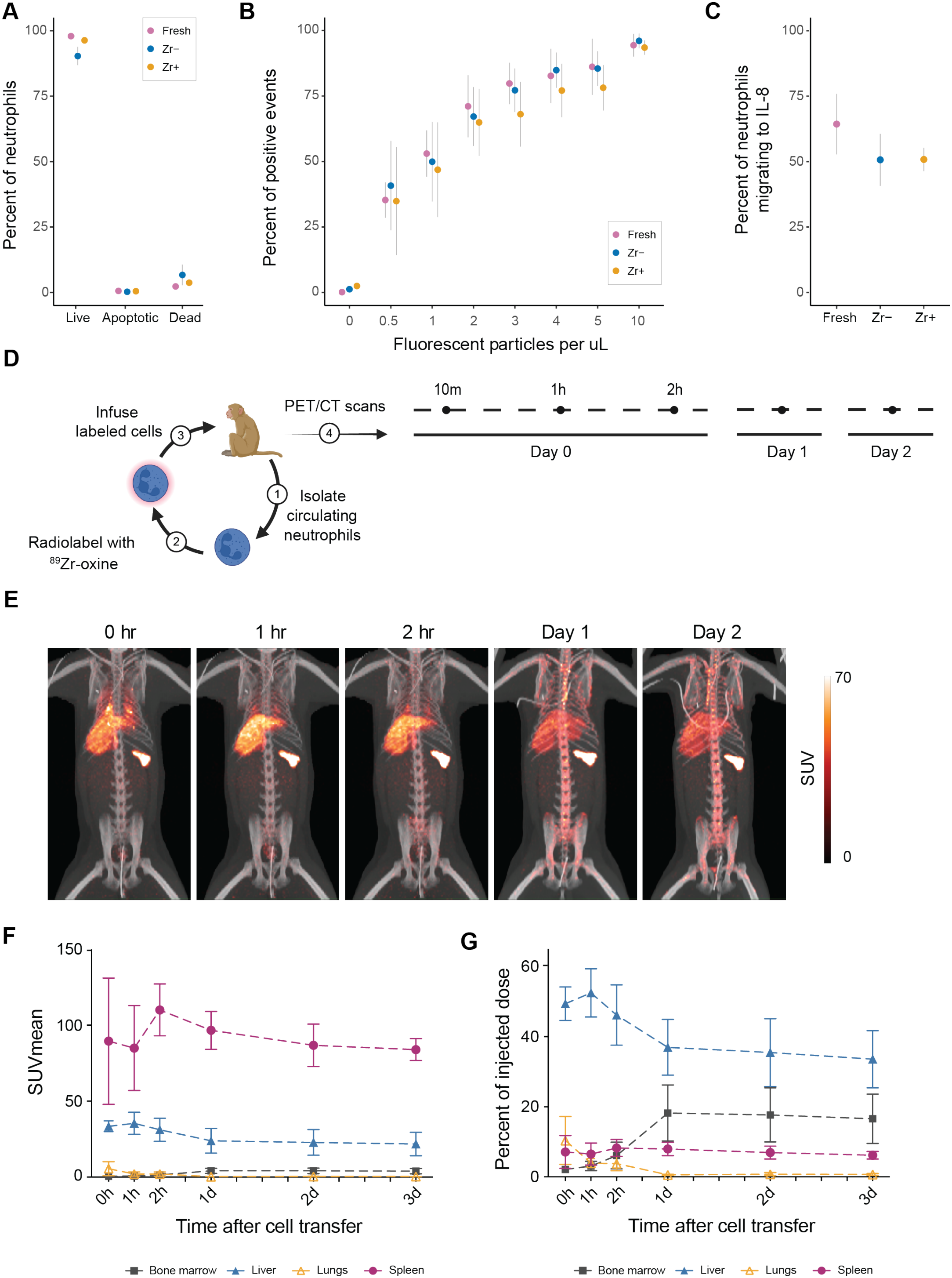
Injected rhesus neutrophils preferentially migrate to and persist in the spleen, liver, and bone marrow. Circulating neutrophils were isolated, labeled *ex vivo* with ^89^Zr-oxine, and reinjected. PET/CT imaging was performed serially to track neutrophil localization over time. **(A)** Neutrophil viability and apoptosis after *ex vivo* ^89^Zr-oxine labeling. Zr+ indicates cells that were radiolabeled. Zr- indicates cells that underwent the same experimental protocol as the Zr+ cells but were not exposed to ^89^Zr-oxine. Fresh cells were assayed in the absence of any experimental manipulation. Results of three independent experiments, each performed on a different day with cells from unrelated adult rhesus macaques. Circles and error bars display the mean ± standard error of the mean (SEM). **(B)** Neutrophil phagocytic capacity after ^89^Zr-oxine labeling. The x-axis represents a concentration range of fluorescent particles. Results of three independent experiments, each performed on a different day with cells from unrelated adult rhesus macaques. Circles and error bars represent the mean ± SEM. Zr+, Zr–, and fresh cells are as defined in the legend for panel (B). **(C)** *In vitro* neutrophil migration after ^89^Zr-oxine labeling. The chemokine IL-8 (CXCL8) was used as a chemoattractant. Results of three independent experiments, each performed on a different day with cells from unrelated adult rhesus macaques. Circles and error bars represent the mean ± SEM. Zr+, Zr–, and fresh cells are as defined in the legend for panel (B). **(D)** Experimental design. Day 0 corresponds to the day of cell labeling and reinfusion. The first imaging session was performed immediately after reinfusion. **(E)** Representative serial maximum intensity projection PET/CT merged images after ^89^Zr-oxine labeled autologous neutrophil reinfusion. SUV = standardized uptake value. **(F)** Quantification of acquired images for mean standardized uptake values (SUVmean). Results of three independent experiments, each performed on a different set of days on an unrelated adult rhesus macaque. **(G)** Quantification of the percent of infused activity in each organ analyzed in (F).

Following reinfusion, rhesus neutrophils accumulated primarily in the liver and spleen. Rapid transit through the lungs was observed, with minimal accumulation in that organ. By day 1, accumulation in the liver had decreased, and accumulation in the bone marrow had increased. The signal was stable between days 1 and 2 (**Figure 1E**). The mean standardized uptake values (SUVmean), which are the mean tissue radioactivity concentrations normalized to the injected dose and body weight, provide a quantitative measurement of these time-dependent signal changes in major organs (**Figure 1F**). Quantification of the decay-corrected percent of injected dose, which reflects the fraction of infused cells homing to each organ, indicates that the liver, followed by the bone marrow and spleen, are the primary sites of neutrophil localization, while the lungs are not a major site of neutrophil accumulation in rhesus macaques. The proportion of neutrophils migrating to the liver decreased from approximately 50% within 1 hour of infusion to approximately 37% on day 1, accompanied by a proportional increase in bone marrow localization, from approximately 4% to approximately 18% (**Figure 1G**).

### The proportion of extravascular neutrophils varies by tissue

While PET/CT shows that reinjected neutrophils primarily migrate to liver, bone marrow, and spleen, it does not provide information on whether the cells are intravascular or extravascular. Extravascular neutrophils have been documented at homeostasis in a mouse model (Casanova-Acebes et al., 2018), but the biology of extravascular neutrophils in primates is unknown. Serial intravascular staining (SIVS), a recently introduced *in vivo* cell-labeling method for the study of immune cell dynamics and localization, enables quantitative differentiation of intravascular versus tissue-localized cells (Potter et al., 2021)(**Figure S1A**).

To quantify the proportions of intravascular and extravascular neutrophils across organs, we infused a fluorescently conjugated anti-CD45 antibody in 3 unrelated adult rhesus macaques. Animals were euthanized 5 minutes after infusion and tissue samples were harvested (**Figure 2A**). We stained processed tissue samples with an antibody panel (**Table S1**) to differentiate multiple lineages of hematopoietic cells (B cells, CD4^+^ or CD8^+^ T cells, monocytes, NK cells, and neutrophils) by flow cytometry. The gating strategy for identifying rhesus neutrophils is described in **Figure S2**.

**Figure 2.**
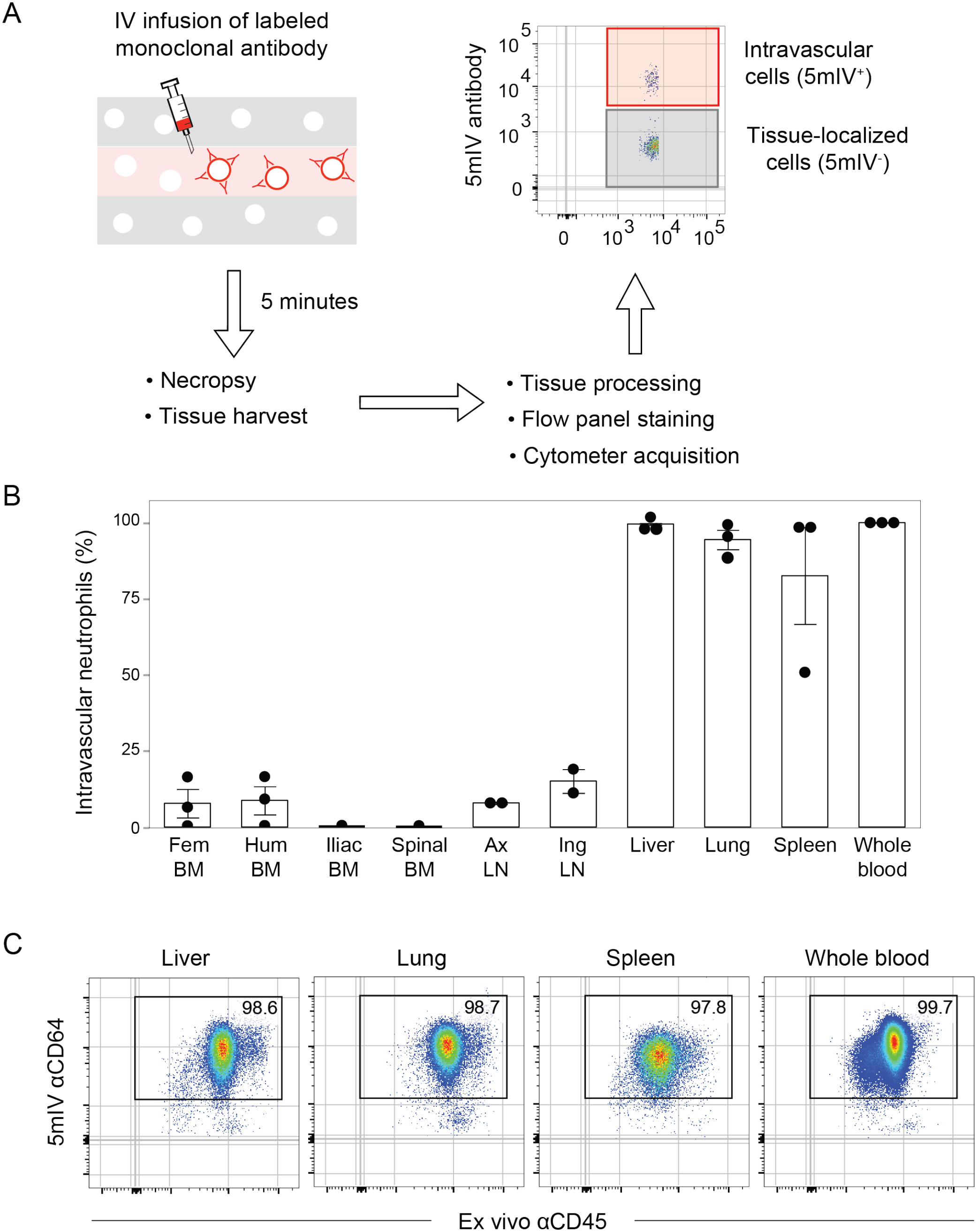
The proportion of extravascular neutrophils varies by tissue. **(A)** Experimental design. Fluorescently conjugated antibody was infused intravenously in rhesus macaques 5 minutes before necropsy (5mIV). Intravascular cells are labeled by the antibody (5mIV^+^) while extravascular (tissue-localized) cells are unlabeled (5mIV^-^). **(B)** Proportion of intravascular neutrophils (labeled by the 5mIV anti-CD45 antibody) across tissues. Each dot represents one biological replicate (unrelated adult rhesus macaque). Bars display the mean and error bars the standard error of the mean. For bone marrow (BM) and lymph node (LN) tissues, when samples of the same type were collected from multiple sites of the same animal (e.g., left and right axillary lymph nodes), the values for that animal were averaged. Ax = Axillary. Fem = Femoral. Hum = Humeral. Ing = Inguinal. **(C)** Anti-CD64 infusions show similar labeling efficacy compared to anti-CD45. Flow cytometry dot plots showing neutrophils from different tissues of the same animal, stained *in vivo* with 5mIV anti-CD64 (αCD64) and *ex vivo* with anti-CD45 (αCD45).

We then assessed whether neutrophils from different tissues had been labeled by the intravascularly infused antibody injected 5 minutes prior to necropsy (5mIV). Labeled neutrophils (5mIV^+^) are intravascular whereas unlabeled neutrophils (5mIV^-^) are extravascular (i.e., tissue-localized). We found substantial differences in the proportion of extravascular neutrophils across tissues. The majority of neutrophils in the bone marrow and lymph node were extravascular (mean proportions 85-99%). In contrast, the mean proportions of extravascular neutrophils in the liver, lung, or spleen were 0.5%, 5.6%, and 17.5%, respectively (**Figure 2B** and **Table S2**).

Using an anti-CD64 antibody as the 5mIV infusion, to specifically target rhesus neutrophils, produced similar results **(Figure 2C)**, indicating that the molecular targets of SIVS infusions can be extended beyond CD45. Of note, as with anti-CD45 (Potter et al., 2021), the *in vivo* anti-CD64 antibody did not prevent subsequent binding of an anti-CD64 in the *ex vivo* flow cytometry antibody panel, despite the two antibodies being of the same clone (**Figure S3**). Sub-saturating labeling is necessary so that both the infused anti-CD64 and the *ex vivo* anti-CD64 can bind, enabling accurate identification of neutrophils.

### Extravascular neutrophils localize to specific tissue compartments

Given that the spleen, liver, and bone marrow are the primary sites of neutrophil localization *in vivo* and having established the presence of extravascular neutrophils in each of these tissues, we performed multiplexed confocal imaging to define the precise tissue localization of SIVS-labeled neutrophils. For these experiments, we first infused a fluorescently conjugated anti-CD45 monoclonal antibody 24 hours before necropsy (24hIV), to allow tracking of cells previously in the vasculature that may be trafficking into the tissues. We then infused an anti-CD45 antibody, conjugated to a different fluorophore, 5 minutes before necropsy (5mIV), to distinguish between intravascular and extravascular cells (**Figure 3A**).

**Figure 3.**
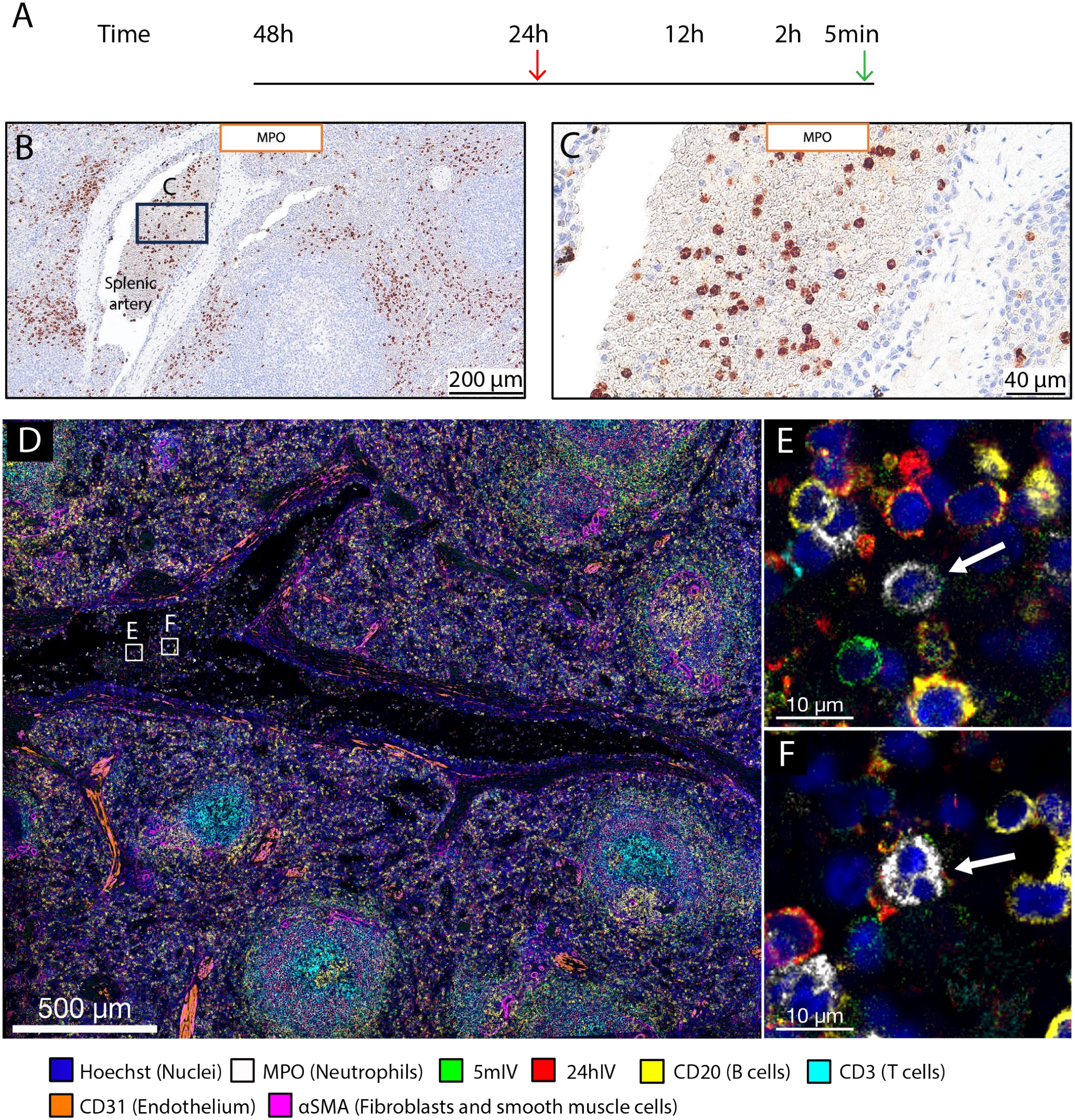
SIVS neutrophils in the spleen can be visualized by multiplexed confocal imaging. **(A)** Schematic of SIVS infusions in Animal 3 from **Table S3**. This animal is used for images in Figures 3, 4, and 5. **(B, C)** Chromogenic myeloperoxidase (MPO) staining of rhesus spleen at the level of the splenic artery, showing the localization of neutrophils. **(D)** Multiplexed staining followed by confocal imaging of rhesus spleen at the level of the splenic artery. Spleen morphology is defined by fibroblasts, smooth muscle cells, endothelial cells, B cells, T cells, and neutrophils. Cellular trafficking history is defined by the 24hIV and 5mIV SIVS markers. **(E)** Inset from panel D highlighting an intravascular neutrophil positive for the 5mIV SIVS marker. **(F)** Inset from panel D highlighting an intravascular neutrophil positive for both the 5mIV and the 24hIV SIVS markers.

The spleen is a highly vascularized organ (Cesta, 2006). Imaging of the spleen showed abundant neutrophils in and around blood vessels (**Figure 3B, C).** Micrographs showed clear evidence that the intravascular neutrophils were stained with the 5mIV SIVS antibody, confirming that 5mIV^+^ cells, as measured by flow cytometry, are intravascular (**Figure 3D, E)**. A small proportion of intravascular neutrophils were co-labeled with the 24hIV infusion, indicating that those cells had also been in circulation the previous day (**Figure 3F**), a finding that was consistent with the tissue flow cytometry data (**Figure S4**).

The spleen is also a highly organized organ with distinct functional regions: red pulp, which makes up ∼75-80% of the tissue by volume, and white pulp, which makes up the remainder **(Figure 4A, B)** (Lewis et al., 2019). B cells tend to be localized in the follicles of the white pulp whereas macrophages are evenly distributed across the red pulp (**Figure 4B)**. As expected, we found that neutrophils in the spleen also tended to be localized in the red pulp (**Figure 4C**). However, unlike the uniform distribution of red-pulp macrophages, splenic neutrophils were primarily found on the edges of B-cell follicles (**Figure 4D**). Although the vast majority of neutrophils in the spleen were intravascular (5mIV^+^) when tissue homogenate was analyzed by flow cytometry (**Fig 2C**), we identified a distinct population of extravascular (5mIV^−^) neutrophils by confocal microscopy (**Figure 4** **E, F)**. Interestingly, these 5mIV^−^ neutrophils co-localize in the perifollicular regions with B cells that were recently in the circulation (5mIV^+^) (**Figure 4G**). In contrast, B cells that were in the circulation 24 hours earlier but have since migrated out of the vascular compartment (24hIV^+^5mIV^−^) are localized deeper in the follicle (**Figure 4H**). These results indicate that extravascular neutrophils in the spleen are a distinct group of perifollicular cells that co-localize with B cells as the latter migrate from circulation into the follicles.

**Figure 4.**
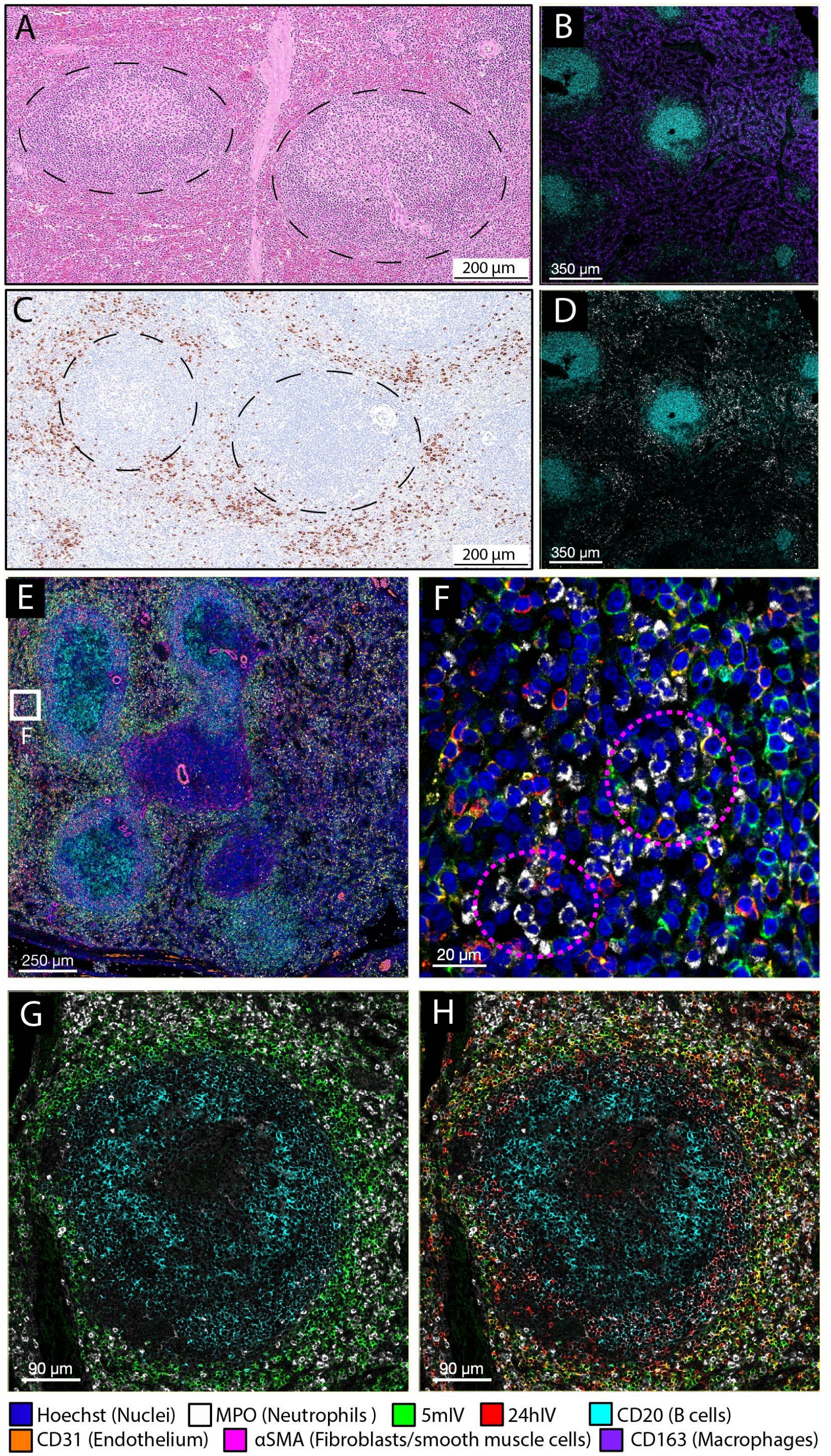
Extravascular neutrophils in the spleen are perifollicular and co-localize with migrating B cells. **(A)** Hematoxylin and eosin staining of rhesus spleen showing two distinct follicles indicated by dashed circles. **(B)** Confocal imaging of rhesus spleen displaying the localization of the white pulp, identified by the presence of B cell follicles, and red pulp, identified by the presence of macrophages. **(C)** Chromogenic myeloperoxidase (MPO) staining of rhesus spleen displaying neutrophil localization in the red pulp. White-pulp follicles are indicated by a dashed circle. **(D)** Confocal imaging of rhesus spleen displaying the localization of neutrophils with respect to the white pulp. **(E)** Multiplexed confocal imaging of rhesus spleen. Morphology is defined by fibroblasts, smooth muscle cells, endothelial cells, B cells, T cells, and neutrophils. Cellular trafficking history is defined by the 5mIV and 24hIV SIVS markers. **(F)** Inset from panel E showing extravascular neutrophils (5mIV^−^) in the perifollicular region. **(G)** Confocal imaging of a B cell follicle with the MPO, CD20, and 5mIV channels on, showing the localization of B cells and neutrophils: 5mIV^−^ follicular B cells are surrounded by 5mIV^+^ B cells and 5mIV^−^ neutrophils. **(H)** Confocal imaging of the B cell follicle shown in (G), with the MPO, CD20, 5mIV, and 24hIV channels on, showing trafficking of 24hIV^+^5mIV^−^ B cells into the core of the follicle with surrounding B cells that tend to be 24hIV^+^5mIV^+^ and neutrophils that tend to be 24hIV^-^5mIV^-^.

Extravascular neutrophils (MPO^+^24hIV^−^5mIV^−^) were also detected in the liver, specifically in portal triads, within the periportal connective tissue, and on both sides of the limiting plate (**Figure 5** **A, B**). Scattered neutrophils were also found in the lobular parenchyma (**Figure 5A**). Some of the parenchymal neutrophils had been in circulation at the 24-hour but not at the 5-minute time point (MPO^+^24hIV^+^ 5mIV^−^), indicating that these cells had been in circulation the previous day, before migrating into the extravascular compartment of the liver prior to the 5mIV infusion (**Figure 5C**). Although few 5mIV^−^ neutrophils were identified by flow cytometry, the fact that these cells are found in distinct locations suggests specific trafficking and possible functional significance of liver neutrophils and underscores the utility of complementary experimental approaches.

**Figure 5.**
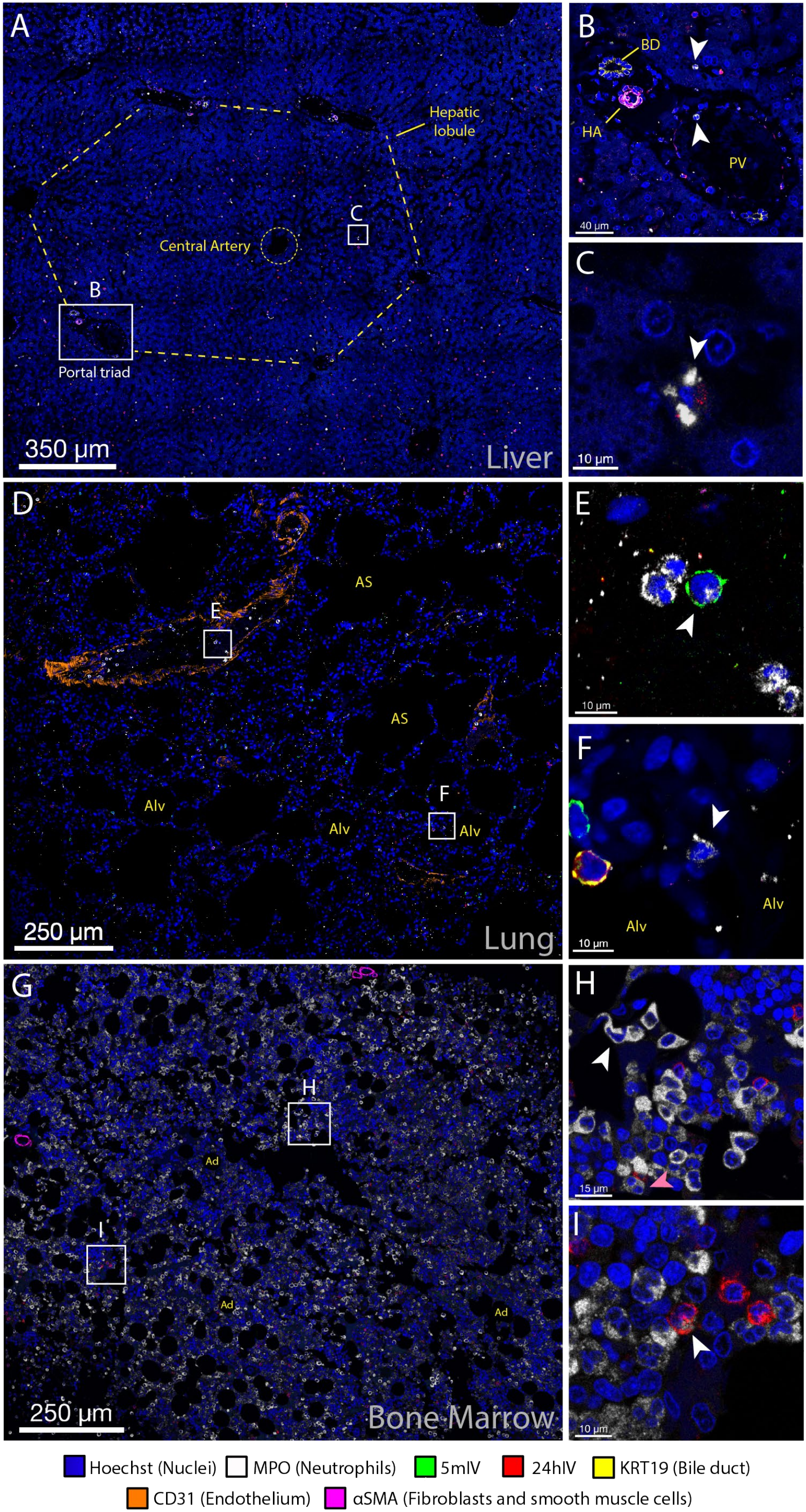
Localization of extravascular neutrophils in liver, lung, and bone marrow. **(A)** Confocal imaging of rhesus liver, showing a hepatic lobule with the central artery and portal triad defined by histology and *ex vivo* immunofluorescence staining for bile ducts and fibroblasts/smooth muscle cells. **(B)** Inset from panel A showing a portal triad with bile duct (BD), hepatic artery (HA) and portal vein (PV). Extravascular neutrophils on both sides of the limiting plate are indicated by white arrowheads. **(C)** Inset from panel A showing the lobular parenchyma with a neutrophil that was in circulation 24 hours but not 5 minutes before necropsy (24hIV^+^5mIV^−^) indicated by the white arrowhead. **(D)** Confocal image of the lung with alveoli (Alv) and alveolar sacs (AS) defined by histology. Blood vessels are defined by *ex vivo* immunofluorescence staining for endothelial cells. **(E)** Inset from panel D showing an intravascular 5mIV^+^24hIV^-^ neutrophil indicated by the arrowhead. **(F)** Inset from panel D showing an alveolar region with an extravascular, tissue-localized (24hIV^−^5mIV^−^) neutrophil in the interalveolar septum. **(G)** Confocal image of the bone marrow with adipocytes (Ad) defined by histology and *ex vivo* immunofluorescence staining for neutrophils and fibroblasts/smooth muscle cells. **(H)** Inset from panel G with a metamyelocyte indicated with a white arrow and a mature neutrophil indicated by a pink arrowhead. **(I)** Inset from panel G with an extravascular mature neutrophil that was previously in circulation (24hIV^+^5mIV^−^) indicated with a white arrowhead.

The confocal imaging findings in the lung confirmed those of PET/CT, namely that the lung is not a major site of neutrophil localization in rhesus (**Figure 5D**). Most of the MPO^+^ cells were localized in the intravascular compartment and were labeled with the 5mIV marker (**Figure 5E**). However, a few extravascular neutrophils (MPO^+^24hIV^−^5mIV^−^) were identified in the interstitium of interalveolar septa (**Figure 5F**).

In the bone marrow, mature neutrophils and neutrophil precursors were negative for the 5mIV marker (**Figure 5 G-H**). All MPO^+^ neutrophil precursors were also negative for the 24-hour marker, indicating that these cells have not yet left the bone marrow niche. A subset of the mature neutrophils in the marrow was MPO^+^24hIV^+^5mIV^-^ (**Figure 5I**), likely representing senescent neutrophils that had returned to the marrow from the vasculature. These findings suggest that the blood-marrow barrier is impermeable to fluorescently labeled SIVS antibodies. This is important, as it indicates that SIVS offers an improvement over existing methods for modeling circulating neutrophil kinetics. Current estimates rely on deuterium incorporation from labeled water into DNA of bone marrow neutrophil precursors, which likely have variable kinetics of maturation and egress, thereby limiting model accuracy. In contrast, SIVS offers the possibility of studying neutrophil kinetics by direct labeling of circulating cells, without concomitant labeling of marrow precursors.

### Quantitative modeling of neutrophil kinetics reveals a short circulating half-life

We next studied circulating neutrophil kinetics by SIVS in 13 unrelated adult rhesus macaques (**Table S3** and **Figure S5A**). Within 10 minutes of antibody infusion, 99.1 – 100% of circulating neutrophils were labeled. The fraction of labeled circulating neutrophils then declined, with a steep decrease in the first 4 hours and values approaching the unlabeled baseline by 24 hours (**Figure 6A**). For each animal, we fitted the decay of the labeled-neutrophil fraction using either a single-exponential model, representing a single apparent clearance timescale, or a double-exponential model, representing two apparent timescales. Fits for individual animals are shown in **Figure S5B**. In three animals (Animals 8 – 10 in **Table S3**), sampling was extended to 48 hours, offering a more complete view of circulating neutrophil kinetics. In each of those three animals, the double-exponential model was favored by the corrected Akaike Information Criterion (AICc) (**Figure 6B**). By 4 hours, the labeled fraction had decreased to 20 -38%, and by 48 hours only 0.38 -0.73% of circulating neutrophils remained labeled. The corresponding model-derived half-lives are short, with a fast component of 0.7 -2.7 hours, and a slower component of 5.5 -12.3 hours. This estimate is substantially shorter than the 18.5-hour circulating half-life estimated in humans using deuterium labeling (Lahoz-Beneytez et al., 2016), although that study reported that, under some model assumptions, their estimate could be as short as 3 hours. The shorter estimate from our model could be due to inter-species differences, or it could be the result of a methodological advantage offered by SIVS. While SIVS directly labels mature circulating neutrophils, deuterium only labels DNA in dividing bone marrow precursors. Importantly, although both approaches can be used to estimate the circulating half-life of neutrophils, neither directly measures the total neutrophil lifespan.

**Figure 6.**
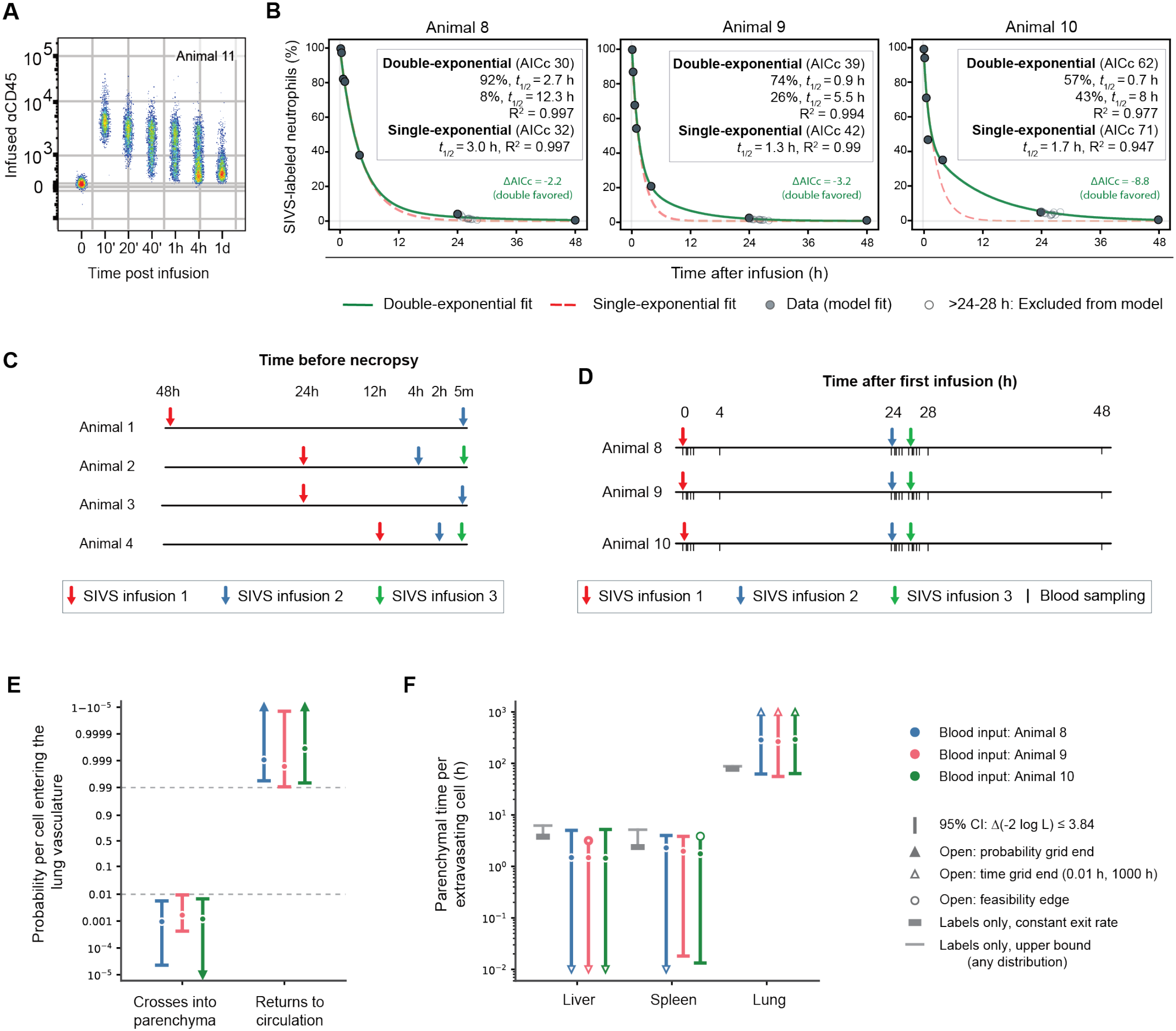
Mathematical modeling of circulating and tissue neutrophil dynamics. **(A)** Representative flow cytometry concatenations of whole blood neutrophils after anti-CD45 infusion showing the reduction of intravascularly labeled neutrophils over time. **(B)** Fitting of neutrophil anti-CD45 staining over time for NHPs given an intravascular infusion at time 0 and sampled for 48 hours. Fits of single- and double-exponential decay functions are shown in red and green, respectively. The fit selected based on the corrected Akaike Information Criterion (AICc) is shown as a solid line and the other fit as a dashed line. For the double-exponential fit, the component weights (fast and slow) are shown as a percentage of the total circulating neutrophil population. Data from all animals is shown in **Figure S5**. **(C)** Schematic of SIVS antibody infusions for the four animals in which multiple tissues were sampled after necropsy. **(D)** Schematic of SIVS antibody infusions and blood collection timepoints for the three animals that were sampled for an extended time (48 hours). **(E, F)** Quantities from the one-population model fitted jointly to blood decay and tissue labeling data. The model was fitted three times, with the blood decay and tissue data from each of the animals that were sampled for 48 hours. Points indicate the best-fitting value for each animal, and the scatter shows how much an estimate depends on the assumed circulating-neutrophil history. **(E)** Probability that a neutrophil entering the pulmonary vasculature crosses into the parenchyma (left) or returns to circulation (right). A logit scale is displayed, with dashed lines at 1% and 99%. Filled triangles mark limits at the ends of the scanned probability range (10⁻⁵ and 1-10⁻⁵), where the profile had not yet reached the threshold, so the interval is open at that end. **(F)** Total time spent in the liver, spleen, or lung parenchyma per extravasating cell. A log scale is displayed. Open triangles mark limits at the ends of the scanned range (0.01 h and 1000 h). Open circles mark limits beyond the profiled values. Grey bars are estimates of extravascular residence from the labels alone, derived from Animal 2. Thick bar: Mean residence under a constant exit rate of recruitment from the organ’s vascular pool. Thin bar: Upper bound that holds for any distribution of residence times.

The observed double-exponential decay could arise from two kinetically distinct neutrophil populations, but it does not necessarily imply population heterogeneity. A double-exponential fit can also result from pooling animals with different single-exponential clearance rates, unbalanced follow-up times across animals, or reversible exchange between a single circulating population and a marginated pool. Thus, the observed double-exponential fit identifies two resolvable time scales, not necessarily two cell populations. We therefore combined the tissue data, which was obtained from four animals (**Figure 6C** and **Figure S6**), with the blood-label decay data from the three animals in which sampling was extended to 48 hours (**Figure 6D**). We used this combined dataset to test whether the observed kinetics are consistent with a second neutrophil population. This model has one circulating blood pool and, for each organ (liver, spleen, lung, and femoral bone marrow), a vascular (marginated) compartment and a parenchymal compartment connected by first-order exchange.

Production adds unlabeled cells to the blood and to the bone marrow parenchyma. With a single circulating population, the model reproduced the biphasic blood decay of the three animals (**Figure S7**). In every fit the model’s circulating-neutrophil curve showed two dominant timescales: a fast phase with a half-life of 0.5 – 1.2 hours and a slow phase with a half-life of 5.2 – 6.4 hours (**Table S4**). The slow phase results from exchange between the circulating and marginated pools. On average, labeled neutrophils leave the blood after 0.8 – 2.4 hours, whereas labeled cells held in the tissue vasculature return to the circulation over hours, explaining the slow phase. By 4 hours after labeling, 60 – 98% of the labeled neutrophils in blood had come from the tissue vasculature. We also fit a variant with two circulating populations, each with its own trafficking rate. This model had 47 free parameters compared to 26 in the one-population model, and the AICc strongly favored the one-population model in every fit (**Table S5**). Therefore, our data do not require a kinetically distinct second neutrophil population, and we adopted instead a single-population model in which double-exponential blood-label decay within an animal arises from exchange between circulating neutrophils and tissue or marginated compartments.

### Neutrophil trafficking kinetics are organ-specific

The combined model was sufficient to determine the fate of a neutrophil entering the lung (**Figure 6E**). Of the neutrophils entering the pulmonary vasculature, an estimated 0.10 -0.17% cross into the parenchyma in the three fits, with upper 95% confidence limits of 0.57-0.94%. The probability of return to circulation is 99.8 – 99.9% with lower 95% confidence limits of 99.1 – 99.4%. In all fits, few neutrophils entering the pulmonary vasculature reached a persistent extravascular pool. These findings are consistent with our flow cytometry and PET/CT results and together indicate that the rhesus lung is a pass-through compartment for neutrophils. For the liver and spleen, the combined model was insufficient to determine the probability of an entering neutrophil crossing into the parenchyma or returning to circulation (**Table S6**). However, the total time a neutrophil spends in the liver or spleen per entry was found to be bounded on both sides, at 2.4 – 12.1 hours across the three fits, in line with vascular pools that hold cells for hours. The parenchymal time per extravasating neutrophil in the liver or spleen has upper 95% limits of 3.8 – 5.2 hours. Interestingly, the small proportion of neutrophils that reach the lung parenchyma has a longer estimated parenchymal time, with a lower limit of 56 -63 hours (**Figure 6F**).

Apart from the model predictions, direct measurements of SIVS neutrophils in tissues reveal substantial differences in kinetics among organs. While nearly all neutrophils in the hepatic or splenic pools are intravascular (**Figure 2B**), in the animal labeled 24 hours, 4 hours, and 5 minutes before necropsy (Animal 2, **Figure 6C**), the 24hIV^-^4hIV^-^5mIV^+^ cells (which had entered the circulation within the last 4 hours) constituted only 2.7% of intravascular hepatic, 8% of intravascular splenic, and 16.1% of intravascular pulmonary neutrophils. In the animals that were sampled serially in blood, 28-80% of neutrophils had entered the circulation within 4 hours of labeling. Therefore, the intravascular pools of neutrophils in organs contain few recently released cells and retain most of the cells for hours.

The labeling regimen in Animal 2 also offers a view of how long neutrophils stay in tissues after they have left the vasculature. The 4hIV^+^ extravascular neutrophils crossed the endothelium after the 4-hour label was given. In the liver and spleen, 64% and 78% of extravascular neutrophils were 4hIV^+^. At steady state, this imposes an upper limit to the mean extravascular residence of 6.2 hours in the liver and 5.1 hours in the spleen (see Extended Methods: Mathematical modeling, Sections 15 and 16). Assuming a constant exit rate, we can estimate residence times of approximately 4 hours (3.7 – 3.9 hours) in the liver and 2.5 hours (2.1 – 2.7 hours) in the spleen, for recruitment from the organ’s own vascular pool, which was 97% and 92% 4hIV^+^ at necropsy. The pattern in the lung was very different: only 4.6% of extravascular lung neutrophils were 4hIV^+^, against 84% of intravascular lung neutrophils, and 95.5% were 4hIV^-^24hIV^-^. Most extravascular lung neutrophils had thus entered the parenchyma more than 4 hours before necropsy. Assuming a constant exit rate, this leads to a mean residence time estimate of 72 – 86 hours for recruitment from the lung’s vascular pool, with an upper limit of 88 hours. The data from the animals that were labeled 24 hours or 48 hours before necropsy (Animals 1 and 3, **Figure 6C**) are concordant, with only a small proportion of extravascular lung neutrophils being 24hIV^+^ (2.1%) or 48hIV^+^ (5.1%), respectively.

Only the spleen held extravascular neutrophils that were in circulation one day before but were already extravascular 4 hours before necropsy. In Animal 2, 7.1% of the extravascular spleen neutrophils (0.2% of total spleen neutrophils) were 24hIV^+^4hIV^-^, compared to 0% in the liver or lung. In Animal 3, 14.8% of extravascular spleen neutrophils were 24hIV^+^, compared to 0% of extravascular hepatic neutrophils. Therefore, a minority of extravascular splenic neutrophils remains in the parenchyma longer than a few hours and likely corresponds to the subset of the perifollicular neutrophil population that is 24hIV^+^5mIV^-^ on tissue sections (**Figure 4H**).

Bone marrow neutrophils were largely extravascular (84 – 99.6%) and the proportion of extravascular marrow neutrophils that had been previously in circulation (24hIV^+^5mIV^-^ or 48hIV^+^5mIV^-^, **Figure 5I**) was low (0.1 -0.5%). The marrow’s relatively small proportion of intravascular neutrophils was more likely to include 24hIV^+^ or 48hIV^+^ cells (0.6 -4.4%), but these proportions are 2 – 12 times lower than those in the spleen or liver (**Figure S6**). This is consistent with the bone marrow’s known functions as a source of newly synthesized neutrophils and a site of elimination of senescent neutrophils. It also indicates that the marrow vasculature serves less as a temporary site of neutrophil margination than the liver or spleen.

These results indicate that the exchange of rhesus neutrophil between circulation and tissues is a highly dynamic and organ-specific process, and that organs often grouped together as part of the ‘reticuloendothelial system’, differ substantially in neutrophil trafficking behavior.

## Discussion

Neutrophil biology is increasingly recognized to extend beyond rapid pathogen clearance and inflammatory responses. In addition to their established roles in host defense, neutrophils contribute to tissue repair, maintenance of tissue homeostasis, tumor biology, and the regulation of adaptive immunity (Casanova-Acebes et al., 2018, Liew and Kubes, 2019, Rosales, 2018). These diverse functions depend on the capacity of neutrophils to circulate, enter tissues, occupy defined anatomical niches, and exchange between tissue and vascular compartments. Here, we quantify neutrophil localization and trafficking dynamics in healthy rhesus macaques by integrating ^89^Zr-oxine PET/CT, serial intravascular staining (SIVS), flow cytometry, multiplexed confocal imaging, and mathematical modeling. Our findings support a model of neutrophil homeostasis as a dynamic and compartmentalized process in which localization, residence time, and blood-tissue exchange differ markedly across organs. ^89^Zr-oxine PET/CT provided a quantitative, whole-body assessment of neutrophil localization. Although neutrophils are often considered primarily circulating cells, our data demonstrates substantial steady-state enrichment within specific organs. Following reinfusion, labeled neutrophils transiently passed through the pulmonary circulation before rapidly redistributing to the liver, spleen and bone marrow. Within one hour, approximately half of the injected ^89^Zr-labeled neutrophils were localized to the liver, whereas substantial fractions of infused cells were also detected in the spleen and bone marrow. The spleen showed the highest ^89^Zr signal, indicating the highest concentration of infused neutrophils among the organs. These organs also exhibited distinct kinetics: liver activity declined during the first 24 hours, bone marrow signal increased proportionally, and splenic activity remained comparatively stable. Between 24 and 48 hours, organ-level activity changed little, consistent with the establishment of a stable distribution of labeled cells. These findings became more evident when the fraction of infused cells localized in each organ was calculated over the 48 hour-imaging period.

A notable finding was the limited accumulation of neutrophils in rhesus lungs at homeostasis. This contrasts with microscopy studies in mice, in which the lung has been identified as a major site of neutrophil localization (Casanova-Acebes et al., 2018), but it is consistent with human SPECT studies after reinfusion of neutrophils labeled *ex vivo* with ^111^In-tropolonate or ^99m^Tc-HMPAO, which showed preferential localization to the liver, spleen, and bone marrow, rather than lung, under homeostatic conditions (Ruparelia et al., 2011).

These cross-species comparisons should be interpreted cautiously because the studies differ in labeling strategies, imaging modalities, and experimental designs. Comparative studies using harmonized neutrophil labeling and *in vivo* imaging approaches will be required to determine whether the apparent murine-primate difference reflects specific biology or methodological differences.

PET/CT identifies where labeled cells accumulate but does not distinguish neutrophils within tissue vasculature from those in parenchyma. SIVS addresses this limitation by labeling circulating leukocytes *in vivo* shortly before tissue harvest. Flow cytometry of SIVS-labeled cells showed that the proportion of extravascular neutrophils varies markedly across tissues. Most neutrophils in bone marrow or lymph node were extravascular, whereas fewer than 3% of neutrophils in liver, spleen, or lung were extravascular. In each of these tissues, multiplexed confocal imaging identified neutrophils that were not in circulation 24 hours or 5 minutes before tissue harvesting (24hIV^−^5mIV^−^), confirming the existence of extravascular populations in diverse and reproducible anatomical sites.

The localization of extravascular neutrophils within tissues indicates that these cells are not randomly distributed. In the liver, extravascular neutrophils were found in portal triads, periportal connective tissue, across the limiting plate, and within lobular parenchyma. In lungs, rare extravascular neutrophils were localized in interalveolar septa. In bone marrow, mature neutrophils and precursors were largely inaccessible to the 5-minute label, indicating that an intact blood-marrow barrier is impermeable to fluorophore-conjugated SIVS antibodies. A subset of mature marrow neutrophils was 24hIV^+^5mIV^-^, supporting the interpretation that some circulating neutrophils return to the marrow parenchyma, likely as senescent cells.

The spleen provided the clearest example of compartmentalized extravascular neutrophil localization. While there has been historical debate, recent three-dimensional reconstructions of microscopy images from human spleens support an open splenic microcirculation in the red pulp and perifollicular capillary network (Steiniger et al., 2011, Steiniger et al., 2022), which would be expected to expose many red-pulp leukocytes to intravascular antibody. In our experiments, intravascular splenic neutrophils were readily labeled by the 5-minute SIVS infusion, whereas a distinct population of extravascular neutrophils remained 24hIV^-^5mIV^-^.

Whereas macrophages were randomly distributed in the red pulp, this population of extravascular neutrophils was strongly enriched in perifollicular regions and co-localized with B cells migrating from the circulation into follicles. Their position and relationship to B cells are consistent with previously described B cell-helper neutrophils in the spleen (Puga et al., 2012, Cerutti et al., 2013). Contrary to the migrating B cells, perifollicular neutrophils appear to form a stable rim around the B cell follicles of the white pulp. The SIVS staining pattern in our experiments does not, by itself, define the developmental origin or residence time of perifollicular splenic neutrophils. These cells could represent circulating neutrophils that entered the extravascular compartment between the 24-hour and 5-minute labeling times, or a population generated locally through extramedullary hematopoiesis. Additional SIVS time points, lineage-tracing approaches, or transcriptional profiling of sorted tissue neutrophils is needed to distinguish among these possibilities.

The bone marrow findings are also important methodologically. Existing estimates of neutrophil circulating half-life have relied on deuterium labeling, which marks dividing precursors in the bone marrow rather than mature circulating neutrophils. Because the interval between the final precursor cell division and egress from the marrow must be estimated, deuterium-based models can yield a wide range of possible circulating half-lives (Lahoz-Beneytez et al., 2016). Our observation that SIVS labels circulating neutrophils without labeling marrow precursors supports its use for direct measurement of neutrophil circulating kinetics and tissue trafficking.

Modeling of circulating SIVS-labeled neutrophils revealed rapid clearance and biphasic decay, with a fast component of 0.7 -2.7 hours and a slower component of 5.5 -12.3 hours. This is substantially shorter than the 18.5-hour circulating half-life estimated from rigorous modeling of human deuterium-labeling data (Lahoz-Beneytez et al., 2016). Deuterium-based estimates of circulating neutrophil half-life are strongly model-dependent, ranging from approximately 3 to 18.5 hours (Lahoz-Beneytez et al., 2016), in part because labeling occurs in proliferating marrow precursors and circulating kinetics must therefore be inferred after accounting for maturation and release. In contrast, SIVS directly labels mature circulating neutrophils, reducing dependence on assumptions about precursor dynamics. This methodological improvement likely contributes to the shorter circulating half-life predicted by our SIVS-based model, although inter-species differences in neutrophil kinetics or the potential for faster removal of antibody-labeled compared to deuterium-labeled neutrophils cannot be excluded.

One potential interpretation of the biphasic decay characteristics of the blood label would be the existence of two kinetically distinct circulating neutrophil populations. This interpretation is appealing, given the transcriptional heterogeneity of circulating neutrophils and growing evidence that neutrophils from different tissues or disease contexts can display tissue- or state-specific phenotypes (Ng et al., 2025, Wigerblad et al., 2022, Montaldo et al., 2022, Grieshaber-Bouyer et al., 2021). The fast and slow kinetic components could, for example, reflect neutrophils released from the marrow in temporally synchronized waves, subsets with differential access to vascular or tissue compartments, or transcriptionally distinct neutrophil states with different trafficking behaviors. However, our experimental data can be reproduced by a single-population model in which biphasic blood-label decay arises from exchange between the circulating neutrophil pool and tissue or marginated compartments. Further work on primate neutrophil kinetics, with even higher temporal resolution, will be needed to distinguish between these possibilities.

Our tissue-trafficking model, which integrates *in vivo* blood and tissue labeling data, strongly supports the concept of the rhesus lung as a near-complete pass-through compartment for neutrophils. Fewer than one in one hundred neutrophils entering the pulmonary circulation cross into the parenchyma. The small, slowly renewed extravascular pulmonary population thus draws a minute share of the neutrophils passing through and, using a single-population model, we find that nearly all others return to circulation. The data were unfortunately insufficient for the model to provide firm quantitative estimates of the same probabilities for liver or spleen.

However, the total time a neutrophil spends in the liver or spleen per entry, and the parenchymal time per extravasating neutrophil in these organs, are predicted to be in the order of hours.

Apart from the model predictions, direct measurement of SIVS cells in tissues revealed marked organ specificity in neutrophil trafficking. Intravascular pools in the liver, spleen, and lung contained relatively few neutrophils that had entered the circulation within the previous 4 hours, consistent with prolonged retention within these intravascular compartments. Extravascular turnover differed substantially among organs: under steady-state and constant-exit-rate assumptions, estimated mean residence times were approximately 4 hours in the liver and 2.5 hours in the spleen, compared with 72 – 86 hours in the lung. The latter is consistent with our previous observation of T lymphocytes that are quasi-resident (have a substantially longer dwell time than other blood cells) in the lung vasculature (Potter et al., 2021). A minority of extravascular splenic neutrophils persisted longer than a few hours, pointing to heterogeneity in residence times and potentially corresponding to the perifollicular population identified by multiplexed confocal imaging. In contrast, bone marrow neutrophils were predominantly extravascular, with few previously circulating cells and less evidence of intravascular margination than in the liver of spleen. Thus, in rhesus macaques at homeostasis, organs often grouped together as part of the ‘reticuloendothelial system’, differ substantially in neutrophil trafficking behavior.

Several limitations should be considered. First, PET/CT tracks reinfused, *ex vivo*-labeled neutrophils and therefore may not capture every feature of endogenous neutrophil behavior. The isolation and *ex vivo* handling of lymphocytes prior to reinfusion, as needed for PET/CT but not SIVS, can lead to altered trafficking (Smith and Ford, 1983). ^89^Zr-oxine labeling involves very low radiation levels and has been shown to have minimal toxicity to *ex vivo*-labeled myeloid cells (Hong et al., 2020, Koyasu et al., 2025). In our study, it did not detectably impair neutrophil viability, phagocytosis, or chemotaxis, but other effects that could alter trafficking cannot be ruled out. Second, SIVS depends on antibody access to vascular spaces and on the persistence of detectable label, which may vary by tissue and marker. Third, confocal microscopy provides anatomical resolution, but it samples limited regions, whereas flow cytometry provides quantitative tissue-level estimates only after tissue processing. Fourth, our trafficking model represents each tissue as one vascular and one parenchymal compartment. Its per-cell quantities do not depend on how many cells a tissue receives, which the data leave undetermined, so it cannot estimate pool sizes, fluxes, or specific sites of clearance. An important strength of the study is that each of these approaches provides complementary information: whole-body distribution, intra- versus extravascular partitioning, anatomical niche localization, and quantitative kinetic parameters, which together enhance our understanding of neutrophil homeostasis in primates.

Conceptually, this work lies at the intersection of two major developments in immunology: the recognition of neutrophils as heterogeneous cells with important homeostatic functions, and the increasing use of quantitative approaches to resolve immune dynamics in space and time. By integrating PET/CT, SIVS, multiplexed imaging, flow cytometry, and mathematical modeling in rhesus macaques, we establish an experimental and analytical framework for measuring neutrophil distribution, tissue localization, and blood-tissue exchange *in vivo*. The non-human primate setting provides a translationally relevant context, as immune-cell distribution and kinetics in NHPs more closely resemble those of humans when compared to rodents (Hong et al., 2020, Medetgul-Ernar and Davis, 2022, Mestas and Hughes, 2004). Our findings establish primate neutrophil homeostasis as a dynamic and compartmentalized process defined by tissue-specific anatomical niches, residence times, and exchange patterns. More broadly, this work provides a foundation for determining how the spatial and kinetic organization of neutrophils shapes immune surveillance, tissue homeostasis, and disease pathogenesis.

## Methods

### Experimental animals

The animal studies were performed on rhesus macaques of Indian, Chinese, or undetermined ancestry. All experimentation complied with ethical regulations at the respective institutions (Animal Care and Use Committees of the Vaccine Research Center, NIAID, NIH; NHLBI, NIH; and Bioqual, Inc.). Macaques were housed and cared for in accordance with local, state, federal, and institute policies in facilities accredited by the American Association for Accreditation of Laboratory Animal Care (AAALAC), under standards established in the Animal Welfare Act and the Guide for the Care and Use of Laboratory Animals. All animals were healthy, as assessed by the facility veterinarian, at the time of the experiments. The general physical health of all animals was monitored before and during all studies. Study animals had not received any vaccines or experienced any known immune challenges in the 12 months prior to these studies.

### Rhesus macaque neutrophil purification

Peripheral blood was collected in EDTA blood collection tubes (Becton Dickinson, Cat. No. 366643). After layering whole blood over Ficoll (Cytiva, Cat. No. 17144002), samples were centrifuged at 700 × g for 30 minutes at room temperature, with no brakes. Granulocytes were then collected and red blood cells were hypotonically lysed with ice-cold deionized water. Lysis was stopped with 4× phosphate-buffered saline (PBS). After blocking with FcR blocking reagent (Miltenyi Biotec, Cat. No. 130-059-901), neutrophils were purified by negative selection immunomagnetic purification with anti-human CD49d PE (Clone: 9F10; BD Biosciences, Cat. No. 555503) and anti-PE microbeads (Miltenyi Biotec, Cat. No. 130-105-639). Neutrophil purity was measured by counting a minimum of 300 cells on a cytospin preparation stained with Kwik-Diff Solution (Thermo Fisher Scientific, Cat. No. 9990700).

## ^89^Zr-oxine neutrophil labeling

^89^Zr-oxine was synthesized as previously reported (Sato et al., 2015). Purified neutrophils were studied either as a fresh sample (stored at 37°C while other cells were being processed), as an unlabeled sample (the protocol for ^89^Zr-oxine labeling was followed, but no ^89^Zr-oxine was added), or as a ^89^Zr-oxine labeled sample. ^89^Zr-oxine labeling was done in PBS at 69.4 kBq per 10^6^ cells in a 30:1 volume ratio of cell suspension to ^89^Zr-oxine, for 5 minutes, at room temperature. Cells were then washed 2 times by centrifugation at 300 × g for 10 minutes at room temperature in PBS with 1% autologous serum. Radioactivity was measured by a dose calibrator (Capintec) during the incubation with ^89^Zr-oxine and after washing. Labeling yield was calculated as a percentage of ^89^Zr activity incorporated during incubation.

### Phagocytosis assay

To test whether neutrophils maintain phagocytic activity after labeling with ^89^Zr, fresh neutrophils, unlabeled neutrophils, and ^89^Zr-labeled neutrophils were exposed to pHrodo Red *E. coli* BioParticles (Thermo Fisher Scientific, Cat. No. P35361). Neutrophils that phagocytose the pHrodo Red *E. coli* BioParticles fluoresce at 585 nm. Detection was performed on a Beckman Coulter CytoFLEX flow cytometer.

### Chemotaxis assay

Chemotaxis was assessed in 24-well transwell plates with 3.0-µm pore inserts (Corning, Cat. No. 3415) coated with 50 µg/mL of collagen I from rat tail (Gibco, Cat. No. A10483-01). Cell culture medium RPMI 1640 with L-Glutamine + 10 mM HEPES + 10% autologous serum (500 µL), with or without 10 ng/mL recombinant rhesus IL8 (Cusabio, Cat. No. CSB-AP003171MOW), was added to the lower chamber. Neutrophils (3 × 10^5^ cells/100 µL culture medium) were added to the upper chamber and incubated for 1 hour at 37°C with 5% CO_2_. Cells were collected separately from the upper or lower chambers and quantified on a Beckman Coulter CytoFLEX flow cytometer with a 180-second acquisition interval at high speed and constant flow. The proportion of migrating neutrophils was defined as the number of cells in the lower chamber over the sum of the cells in the upper and lower chambers.

### Viability and apoptosis assays

Quantitative analysis of live, apoptotic, or dead cells was performed on fresh, unlabeled, or ^89^Zr-oxine labeled neutrophils, using the Annexin V & Dead Cell Kit (Cytek Biosciences, Cat. No. 4700-1485). This kit uses Annexin V to detect apoptotic cells and 7-AAD as an indicator of cell death. Flow cytometry was performed on a Guava Muse Cell Analyzer (Cytek Biosciences) for fresh cells, or a CytoFLEX flow cytometer (Beckman Coulter) for labeled cells.

### Neutrophil tracking by PET/CT imaging

Animals were anesthetized, and deferoxamine was infused through a central venous catheter at an initial dose of 500 mg/2-4 hours, starting 10 minutes before the labeled-cell infusion. Deferoxamine infusion was continued at 2-3 mg/kg/hour until the end of the imaging study on Day 2. Autologous ^89^Zr-oxine-labeled neutrophils were administered intravenously, followed by a saline flush. PET/CT imaging was serially acquired on a GE Discovery MI DR PET/CT system, scanning for 5 minutes per bed position on Day 0 (immediately after cell infusion and at 1 hour- and 2 hour-timepoints), extending to 6 and 7 minutes on Days 1 and 2, respectively, for 4 or 5 bed positions to cover the torso of the animal. Acquired PET images were reconstructed with the GE Q CLEAR algorithm. MIM software (version 7.3.3) was used to quantify and visualize the images. Volumes-of-interest were drawn delineating the tissue edges defined by CT images and subtracting the PET signal spillover from adjacent organs. The decay corrected percent of injected dose (% ID) was calculated by dividing the decay corrected organ ^89^Zr-activity by the injected activity.

### Serial intravascular staining (SIVS)

Fluorescently conjugated anti-CD45 (Clone: ITS_rhCD45; manufactured in house) or anti-CD64 (Clone: 10.1; BioLegend, Cat. No. 305008) were diluted in sterile Hank’s Buffer Salt Solution (Gibco, Cat. No. 14175095) to a dose of 100 ug/kg of animal body weight. 5 mL of diluted antibody was intravenously infused into the saphenous vein. Whole blood was sampled from a distal site, generally the femoral vein.

### Flow cytometry for SIVS

Whole blood samples (100 µL) were lysed with 5 mL of 10× RBC lysis buffer (BioLegend, Cat. No. 420301) diluted in water to a final concentration of 1×, for 5 minutes, at room temperature. Tissue samples were processed into single-cell suspensions according to published methods (Casanova-Acebes et al., 2018). All samples were washed with PBS before staining. Cells were stained with 100 µL of a 1:800 dilution of LIVE/DEAD Fixable Blue Dead Cell Stain (Thermo Fisher Scientific, Cat. No. L34961) in PBS, for 20 minutes. Cells were washed with staining buffer (RPMI1640 with 4% HIFBS), then stained with 100 µL of an *ex vivo* panel of antibodies (**Table S1**), diluted in staining buffer with 5% Super Bright Complete Staining Buffer (eBioscience, Cat. No. SB-4401-75) for 30 minutes in the dark, at room temperature. After staining, samples were fixed in 0.5% paraformaldehyde, diluted in PBS, and detected on a BD FACSSymphony A5 flow cytometer. Data were analyzed with FlowJo (BD Biosciences) version 10.10.0, and JMP (SAS Institute) version 16.2.0.

### Histopathology

Specimens were fixed in 10% neutral buffered formalin, processed, and blocked in paraffin for histological analysis. All samples were sectioned at 5 µm and stained with hematoxylin and eosin for routine histopathological assessment. Samples were evaluated by a board-certified veterinary pathologist, in a blinded manner. Sections were examined by light microscopy using an Olympus BX51 microscope and photographs were taken using an Olympus DP28 camera.

### Immunohistochemistry

Samples were stained with the Bond RX automated system using the Polymer Refine Detection Kit (Leica Biosystems; Cat. No. DS9800), following the manufacturer’s protocol. Sections were dewaxed with Bond Dewax Solution (Leica Biosystems; Cat. No. AR9222) at 72°C for 30 seconds, then rehydrated with graded alcohol washes and a wash buffer solution. Heat-induced epitope retrieval was performed using Epitope Retrieval Solution 1 (Leica Biosystems; Cat. No. AR9961), heated to 100°C for 20 minutes. A peroxide block (Leica Biosystems; part of Cat. No. DS9800) was applied for 5 minutes to quench endogenous peroxidase activity prior to applying an anti-myeloperoxidase antibody (1:1000, Abcam; Cat. No. Ab208670; clone EPR20257) for 15 minutes. The primary antibody was diluted in Background Reducing Antibody Diluent (Dako; Cat. No. S3022). The tissue was then treated with an anti-rabbit HRP polymer (Leica Biosystems; part of Cat. No. DS9800) and colorized with Diaminobenzidine (DAB) chromogen for 10 minutes. Slides were counterstained with hematoxylin.

### Immunostaining and multiplexed confocal microscopy

Slides of formalin-fixed, paraffin-embedded tissue sections were dewaxed with Bond Dewaxing Solution (Leica Biosystems, Cat. No. AR9222) at 72°C for 30 seconds, then re-hydrated with graded alcohol washes and 1× Bond Wash Solution (Leica Biosystems, Cat. No. AR9590). Heat-induced epitope retrieval was performed using Epitope Retrieval Solution 1 (Leica Biosystems, Cat. No. AR9961) heated to 100°C for 20 minutes. The slides were transferred into PBS (Gibco, Cat. No. 10010-023). Prior to immunolabeling, the areas of the slides with the tissue sections were outlined with Super Pap Pen Liquid Blocker (Ted Pella, Cat. No. 22309). Sections were re-hydrated in PBS, blocked and permeabilized in blocking solution composed of 0.04% saponin (Sigma, Cat. No. S7900), 1% BSA (Sigma-Aldrich, Cat. No. A9418), Fc Block (1:100, BioLegend, Cat. No. 422302), Hoechst 33342 (5mg/ml, Sigma, Cat. No.14533), in PBS, for one hour at room temperature.

Subsequently, tissue sections were incubated in primary antibodies at 4°C overnight. **Table S7** provides detailed information on the antibodies used. The next day, sections were brought to room temperature and incubated with secondary antibodies (**Table S7**) for 2 hours at room temperature, in the dark. Three additional washes (∼1 minute each) were performed and tissue sections were covered with ProLong Gold Antifade Mountant (Thermo Fisher Scientific, Cat. No. P36934) to mount #1.5 glass coverslips (Electron Microscopy Sciences, Cat. No. 72204-04). Mounting medium was allowed to cure for at least 24 hours before confocal imaging.

All micrographs were captured on a Leica Microsystems TCS X SP8 confocal system. Acquisitions were performed using an HC Plan-Apochromatic CS2 63X/1.4NA oil immersion lens (Leica Microsystems) using a solid-state 405 nm laser and specific laser lines in the visible spectrum, depending on the staining performed, through a Leica Microsystems White Light Laser (WLL), employing the frame modality of laser scanning to avoid crosstalk among channels, with line averaging set to 4. Micrographs (1024 X 1024 XY pixel format) were saved as .lof files and then converted into .ims files. Imaris 10.2 (Bitplane) was then used to analyze, make linear adjustments to levels, crop the images when needed, and export 300 dpi .tiff files to assemble the figure montages.

For images of the spleen, multiplexing of 8 or more fluorophores required staining of two serial sections. Sections were independently stained and imaged. Identification of the same x- and y-position of each section was performed under the microscope before image capture, and images were taken sequentially using the same imaging parameters. Upon image capture, each serial section was aligned with SimpleITK Imaris extensions (Yaniv and Lowekamp, 2023, Radtke et al., 2022) using the injected SIVS antibodies as reference.

### Mathematical modeling

To characterize circulating neutrophil kinetics and obtain circulation half-lives, we fitted individual SIVS-labeled blood neutrophil time courses from 13 animals to single- and double-exponential functions (**Figure S5**). The quality of single- or double-exponential fits was compared using the corrected Akaike information criterion (AICc) and the Bayesian information criterion (BIC).

To obtain mechanistic insights into neutrophil trafficking in different organs, we also developed a model in which blood-tissue trafficking was described by differential equations linking circulating blood to vascular (marginated) and extravascular (parenchymal) compartments in liver, spleen, lung, and femoral bone marrow.

Per-cell rates described tissue vascular entry, extravasation, return from parenchyma to vasculature, return from tissue vasculature to circulation, and parenchymal death or terminal retention. The model included unlabeled-cell production into blood and marrow parenchyma and irreversible loss to untracked sites, assuming a steady state before labeling and no proliferation of tracked neutrophils. The data for the model was provided by assays in which four animals received antibody labels in different regimens: 48 hours, 24 hours, 24 and 4 hours, or 12 and 2 hours before necropsy. Additionally, in these four animals a label was given 5 minutes before necropsy (5mIV) to distinguish vascular from extravascular cells (**Figure 6C** and **Figure S1**). Infusions were assumed to label all circulating or tissue-vascular cells, but not cells in the parenchyma. These data provided label combinations, for instance, ’24h^+^4h^-^5mIV^+^’ for cells that were in the blood at 24 hours and 5 minutes before necropsy but not at 4 hours. The tissue data alone did not sufficiently constrain the exchange between circulation and tissues. Therefore, we combined it with blood-label decay data from the three animals that were tracked for 48 hours (**Figure 6D**). The total objective of the fits was, thus, a combination of the blood label data and the label combinations obtained from the tissue analysis. Optimization scripts and identification of 95% confidence intervals used Python, NumPy and SciPy.

In addition to dynamic modeling, we performed a residence-time analysis based on the tissue label composition data directly. Full model equations and further details of the modeling assumptions, fitting procedures, uncertainty and sensitivity analyses, as well as residence-time calculations, are provided in the supplementary materials under ‘Extended methods: Mathematical modeling’. Code, data, and cached fits, together with instructions, are also provided for reproducibility.

## Acknowledgements

This work was supported by the Intramural Research Programs of the National Institute of Arthritis and Musculoskeletal and Skin Diseases, the National Cancer Institute, the National Institute of Allergy and Infectious Diseases, and the National Heart, Lung, and Blood Institute, all at the U.S. National Institutes of Health. This work utilized the computational resources of the NIH high-performance computing Biowulf cluster (https://hpc.nih.gov) and the NIAID high-performance computing Skyline cluster. This work utilized the resources of the NIAMS Light Imaging Section.

## NIH Disclaimer

This research was supported by the Intramural Research Program of the National Institutes of Health (NIH). The contributions of the NIH authors are considered Works of the United States Government. The findings and conclusions presented are those of the authors and do not necessarily reflect the views of the NIH or the U.S. Department of Health and Human Services.

## Notes

### Competing Interest Statement

The authors have declared no competing interest.

