## Supplemental Materials for "Neutrophil homeostasis is defined by spatial organization and tissue-specific kinetics"


**This PDF file includes:**

**Supplementary figures referenced in the manuscript:**


**Figure S1:** Extracting positional, trafficking, and kinetic information from SIVS experiments.

**Figure S2:** Gating strategy for identifying rhesus neutrophils by flow cytometry.

**Figure S3:** Infusion of anti-CD64 does not saturate rhesus neutrophil CD64 receptors.

**Figure S4:** Flow cytometry plots of neutrophils labeled by 24hIV and 5mIV SIVS antibodies.

**Figure S5:** Modeling of circulating neutrophil kinetics for individual animals.

**Figure S6:** Percent of SIVS-labeled neutrophils in tissues.

**Figure S7:** One circulating population reproduces the biphasic blood-label decay.


**Supplementary tables referenced in the manuscript:**


**Table S1:** Antibody panel used for *ex vivo* flow cytometry.

**Table S2:** Mean percentages of intravascular ($5mIV^+$) neutrophils across rhesus tissues.

**Table S3:** Animal demographics.

**Table S4:** Exponential modes of the model-derived circulating-neutrophil kinetics curve.

**Table S5:** One- versus two-population model.

**Table S6:** Model-derived trafficking quantities.

**Table S7:** Antibodies used for confocal microscopy.


**Extended methods – Mathematical modeling:**


1. Data entering the analysis.
2. Descriptive fits to the blood decay.
3. The compartmental model.
4. Labels and predicted observables.
5. Fitting.
6. Fitting objective.

7. The marginated-to-circulating ratio.
8. Optimization
9. The two-population variant.
10. Derived quantities.
11. Confidence intervals.
12. Reported quantities.
13. Model without parenchymal return.
14. Software and reproducibility.
15. Residence times from the labels.
16. Additional details on the modeling results.

Four tables are part of Section 16 but not referenced in the manuscript:

**Table S8:** Blood-only descriptions against the joint fit.

**Table S9:** Apparent blood label decay rate ($h^{-1}$).

**Table S10:** Extravascular residence from the 4-hour label (Animal 2).

**Table S11:** Label-based readouts vs model predictions for the same experiment.

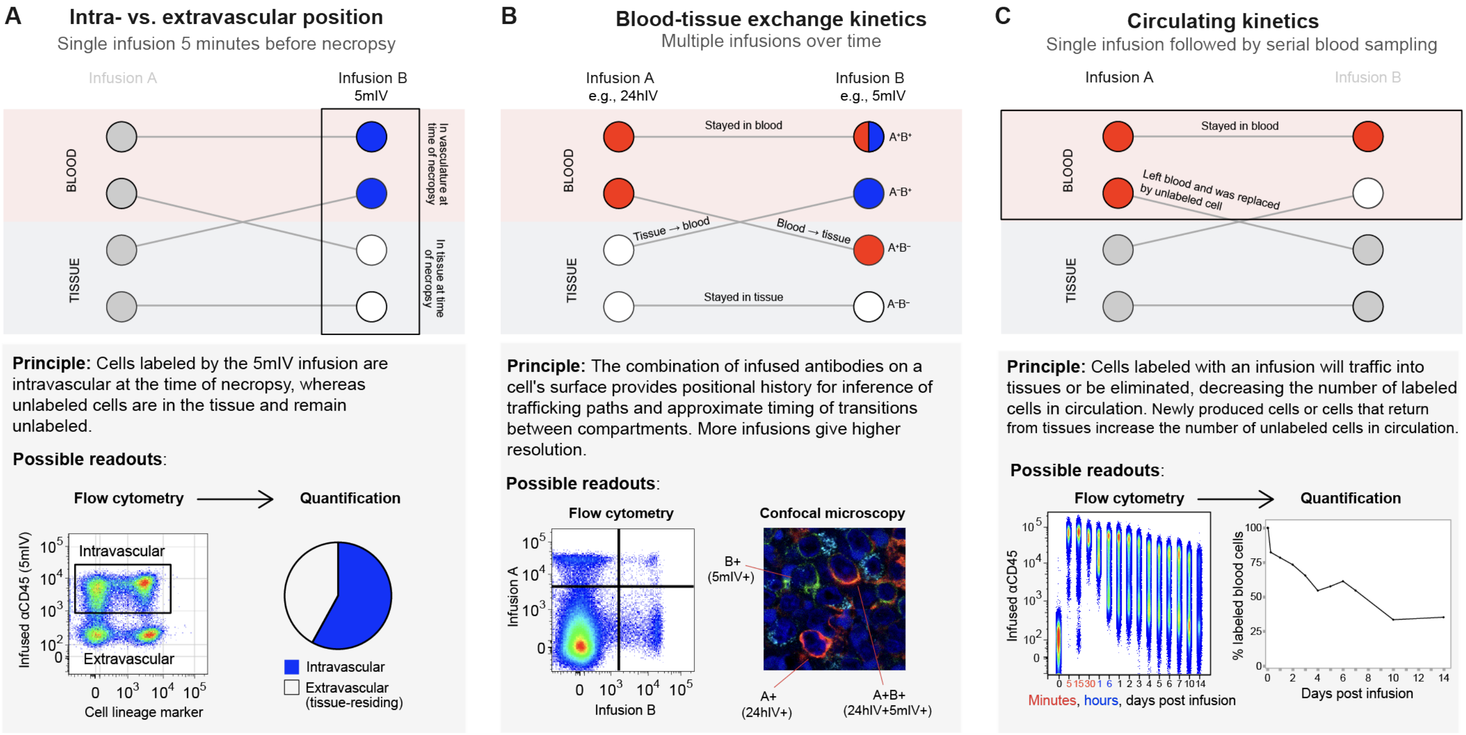


**Figure S1. Extracting positional, trafficking, and kinetic information from SIVS experiments**. Schematic overview of how different questions about circulating and tissue-residing cells can be addressed by SIVS experiment. **(A)** Intravascular vs. extravascular position. Infusion B is given 5 minutes prior to necropsy, while infusion A is not considered in this analysis. Cells that are labeled by infusion B are considered to be intravascular whereas cells unlabeled by infusion B are considered to be extravascular at the time of necropsy. A representative flow cytometry dot plot of $CD3^+$ T cells in the lung is shown with staining for the 5mIV antibody (y-axis) and for CD8 (x-axis). The results are quantified in the adjacent pie chart. **(B)** Blood-tissue exchange kinetics. Infusion A and B are given at different times. Each labels cells that are in the blood at the time of infusion. After both infusions are given, the combination of infusion labels describes a cell's trafficking path throughout the experiment. For example, $A^+B^+$ cells were in the blood at both infusion time points and likely stayed in the blood throughout the experiment, $A^+B^-$ cells moved from the blood into the tissue, $A^-B^+$ cells moved from the tissue into the blood, and $A^-B^-$ cells remained in the tissue throughout the experiment. A representative flow cytometry dot plot of $CD8^+$ T cells in a lymph node is shown, with infusion A occurring 24 hours prior to necropsy and infusion B occurring 6 hours prior to necropsy. A representative confocal microscopy image is also shown, illustrating a cell tissue that was in circulation 24 hours before necropsy ($A^+$, or $24hIV^+$), a cell that was in circulation 5 minutes before necropsy ($B^+$ or $5mIV^+$), and a cell that was in circulation at both infusion time points ($A^+B^+$, or $24hIV^+5mIV^+$). **(C)** Circulating kinetics. Infusion A is given > 5 minutes before necropsy, while infusion B is not considered in this analysis. Infusion A labels all leukocytes in the circulation at the time of infusion. Over time, cells either remain in the blood or leave the blood by destruction or migration into tissues. As labeled cells leave the blood, unlabeled cells are released into the blood (if newly synthesized) or return to the blood after exiting the tissues and lymphatic system. The change in the proportion of labeled cells in the blood over time reflects the rate at which cells leave the blood. A representative concatenation of flow cytometry dot plots of total PBMCs is shown, with the staining of infusion A from samples collected at different times after infusion (minutes in red, hours in blue, days in black). This data is quantified as a line graph to show blood-label decay over time.

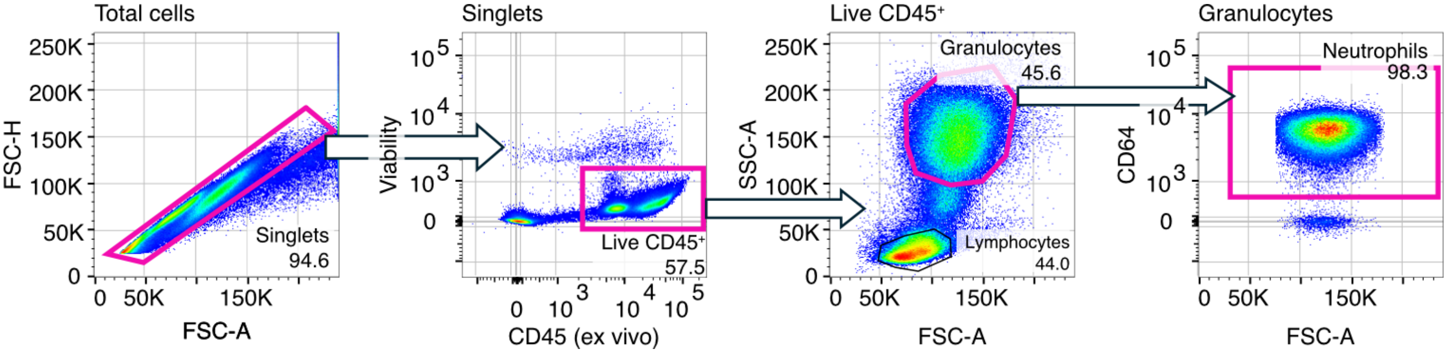


**Figure S2. Gating strategy for identifying rhesus neutrophils by flow cytometry.** Representative bivariate dot plots of pairwise flow cytometry parameters used for gating. The cell population shown in each plot is indicated by the label above the graph. The name of the gated population is indicated next to the pink gate. Rhesus neutrophils were defined as singlets, live cells (negative for viability dye), *ex vivo* CD45$^+$, granulocytes by forward and side scatter, and CD64$^+$. FSC-H = Forward-scatter height. FSC-A = Forward scatter area. SSC-A = Side-scatter area.

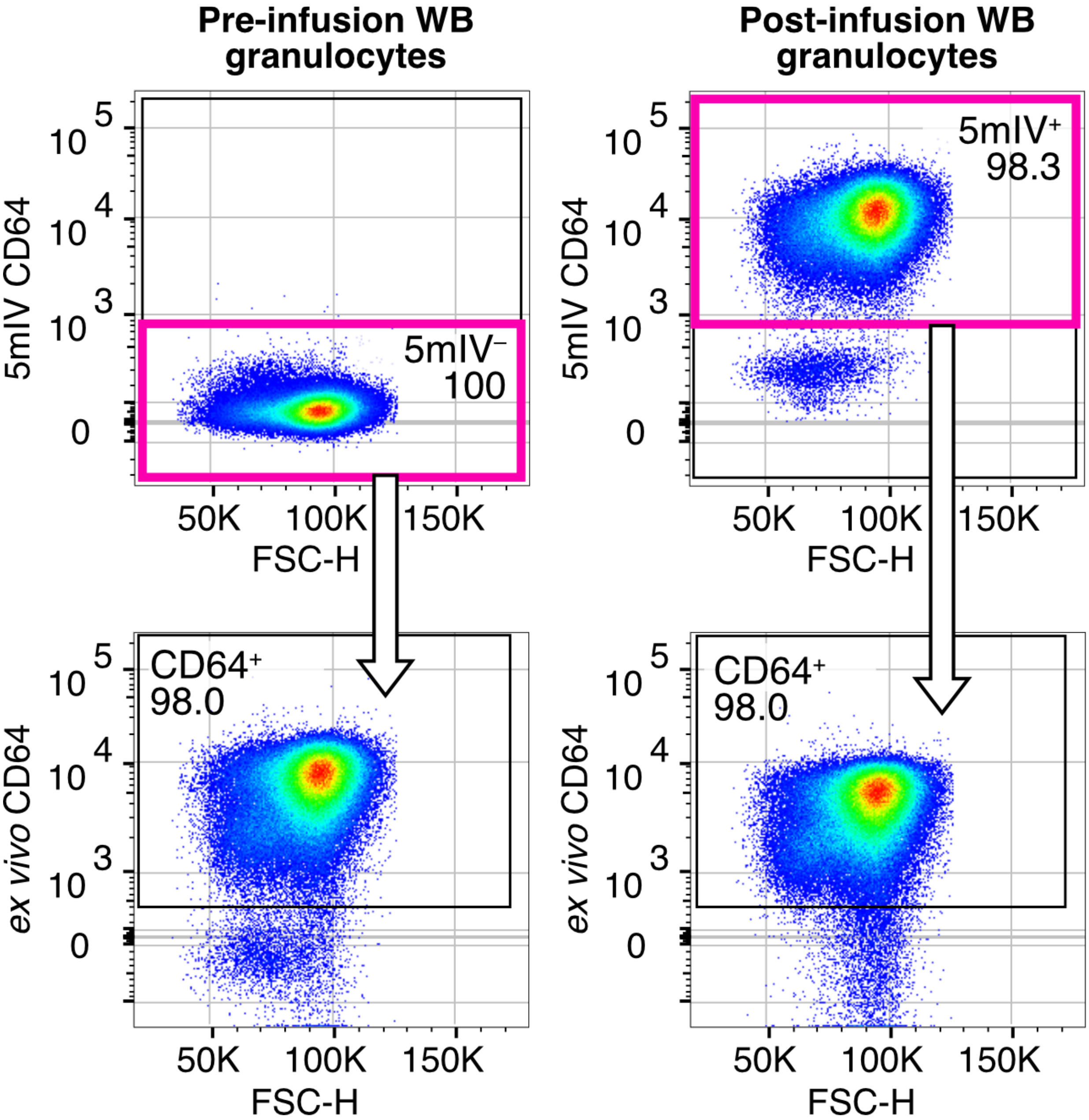



**Figure S3**. **Infusion of an anti-CD64 SIVS antibody does not saturate rhesus neutrophil CD64 (FC gamma receptor Ia).** Top: 5mIV labeling of whole blood neutrophils pre- (left) and post- (right) anti-CD64-PE. Infusion was given 5 minutes before necropsy. Bottom: Ex vivo staining of $5mIV^+$ cells with anti-CD64-APC/Fire750.

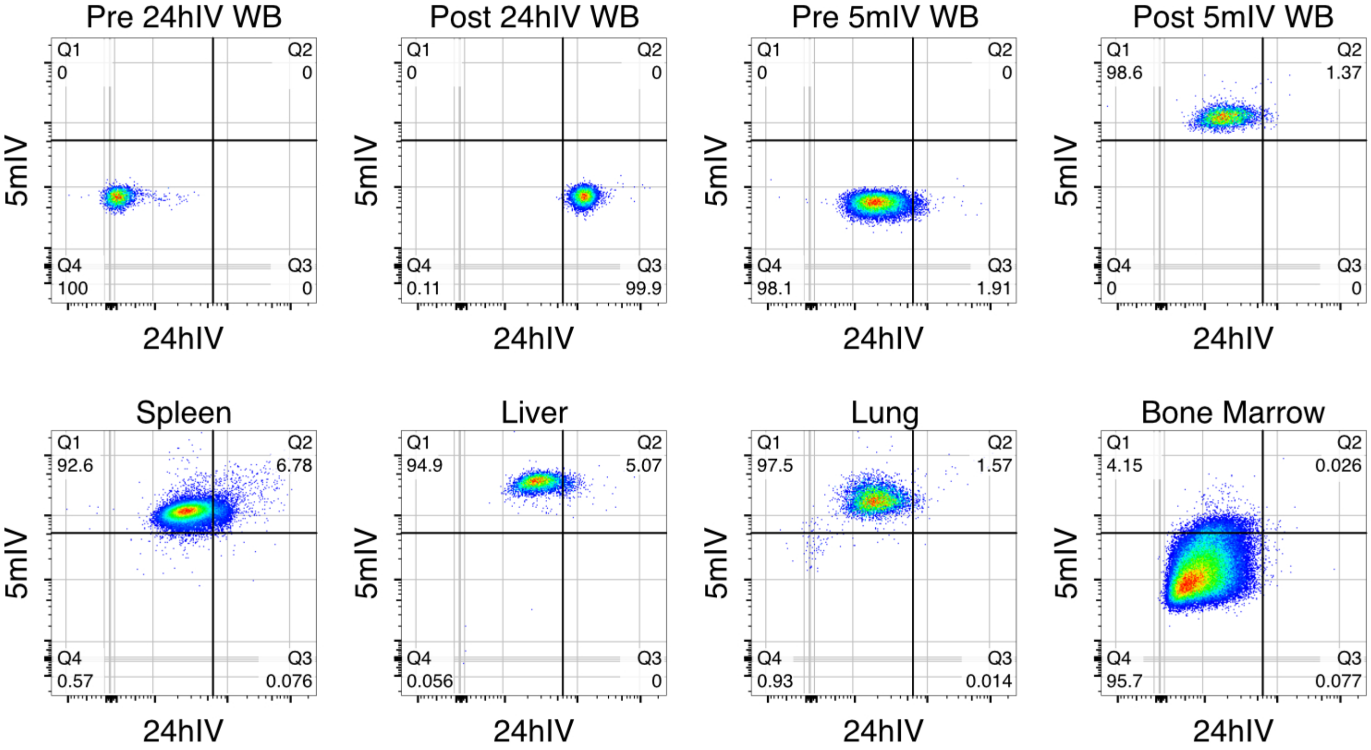


**Figure S4**. **Flow cytometry plots of neutrophils labeled by 24hIV and 5mIV SIVS antibodies.** Animal 3 was given one infusion of anti-CD45 at 24 hours before necropsy (24hIV) and a second infusion of anti-CD45 at 5 minutes before necropsy (5mIV). Labeling from the infused antibodies is shown for neutrophils in whole blood (WB) sampled throughout the experiment (top) and neutrophils from indicated tissues harvested at necropsy (bottom). For reference, Animal 3 is imaged in **Figures 3-5**.

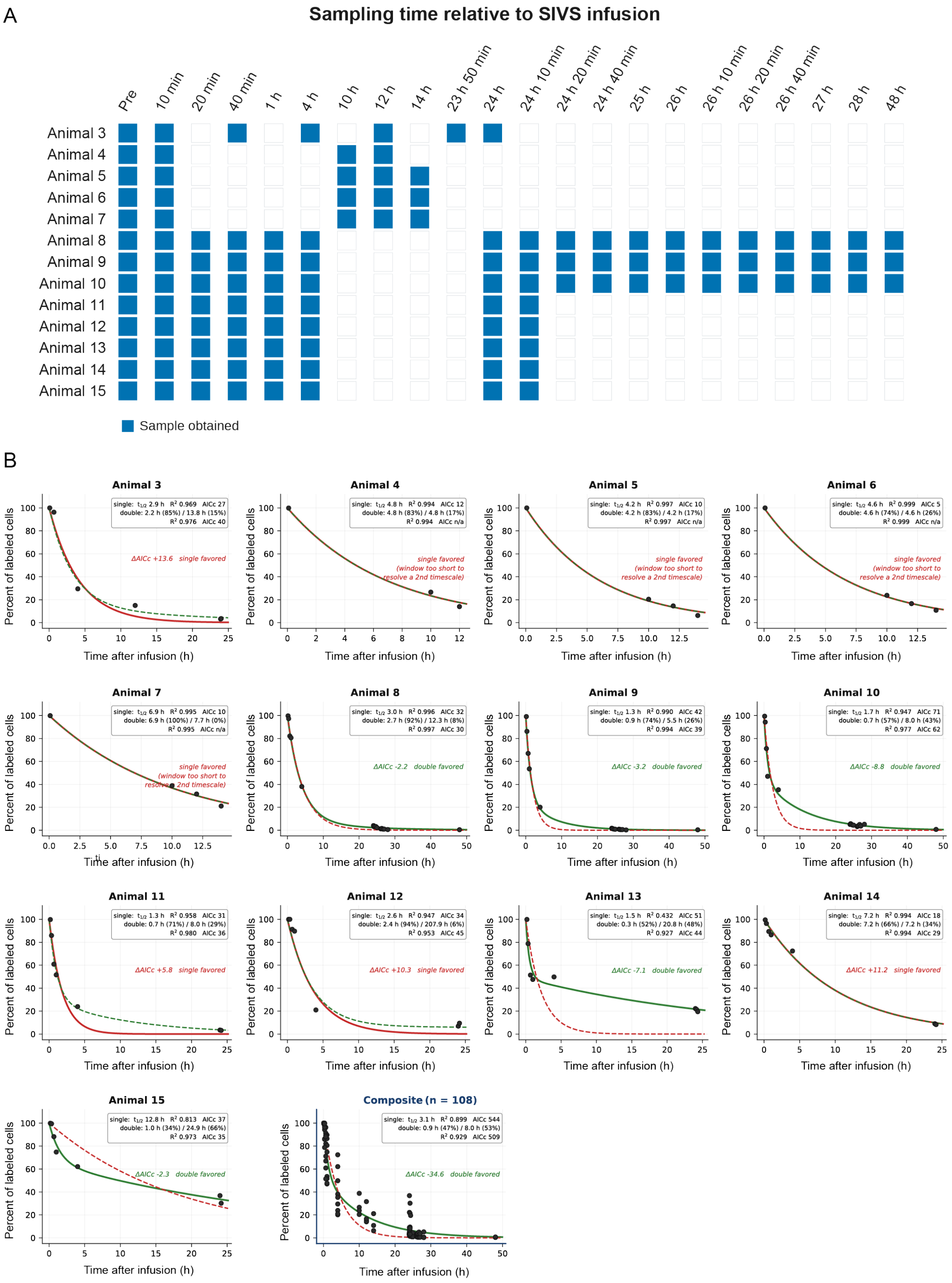



**Figure S5. Modeling of circulating neutrophil kinetics for individual animals. (A)** Peripheral blood sampling schedule for the 13 animals in which circulating neutrophil kinetics was studied. Time is relative to a single SIVS infusion. **(B)** Neutrophil kinetics for individual animals with single (red) or double (green) exponential fits. Each panel displays one biological replicate (unrelated healthy adult rhesus macaques, n = 13) and a composite of pooled data from all animals (n = 108 measurements) is shown at the bottom. In each panel, dots represent the SIVS-labeled share of circulating neutrophils at a given time point. The box insets display the estimated half-lives [t for single-exponential fits; t1 (fast) and t2 (slow) for double-exponential fits], coefficient of determination ($R^2$), and corrected Akaike Information Criterion (AICc) for each fit. The model with the lowest AICc represents the best tradeoff between goodness-of-fit and parsimony. The best fit, based on the AICc, is indicated by a solid line, while the other fit is indicated by a dashed line.

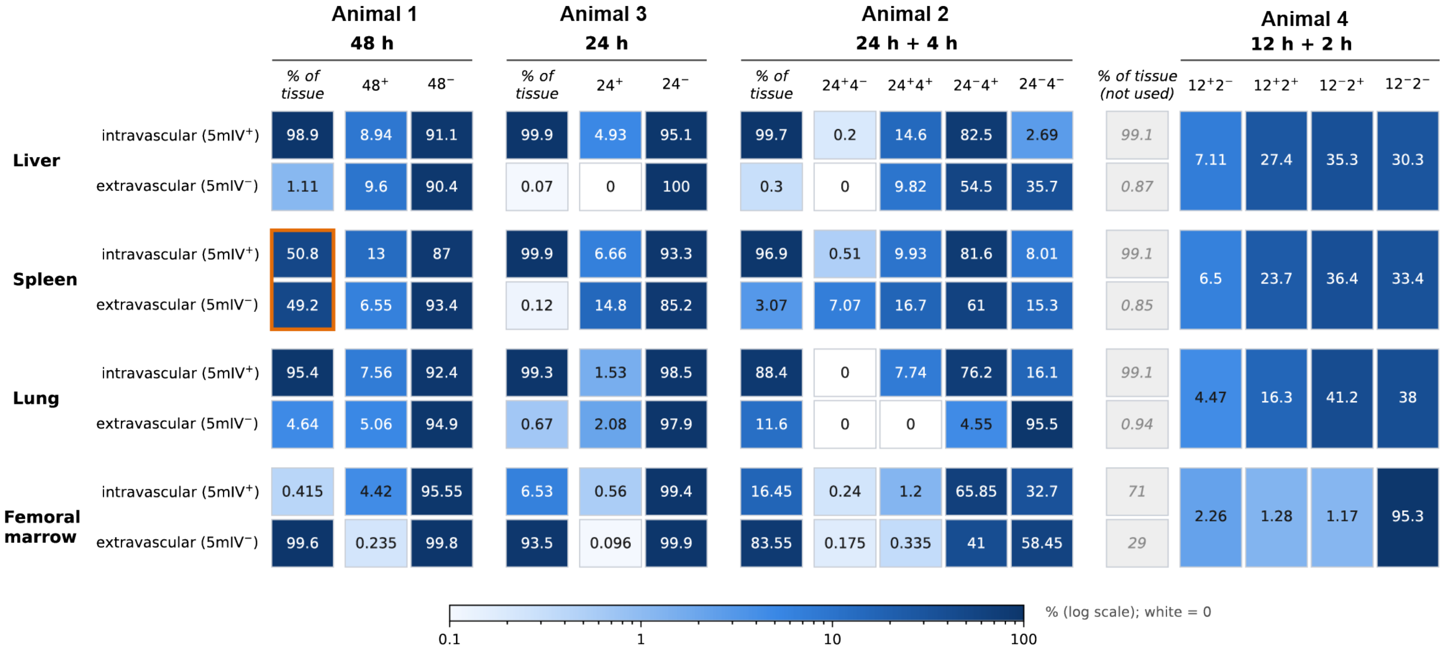

| | | Animal 1<br>48 h | | | Animal 3<br>24 h | | | Animal 2<br>24 h + 4 h | | | | | | Animal 4<br>12 h + 2 h | | | |
|---|---|---|---|---|---|---|---|---|---|---|---|---|---|---|---|---|---|
| | | *% of tissue* | $48^+$ | $48^-$ | *% of tissue* | $24^+$ | $24^-$ | *% of tissue* | $24^+4^-$ | $24^+4^+$ | $24^-4^+$ | $24^-4^-$ | *% of tissue (not used)* | $12^+2^-$ | $12^+2^+$ | $12^-2^+$ | $12^-2^-$ |
| **Liver** | intravascular ($5mIV^+$) | 98.9 | 8.94 | 91.1 | 99.9 | 4.93 | 95.1 | 99.7 | 0.2 | 14.6 | 82.5 | 2.69 | *99.1* | 7.11 | 27.4 | 35.3 | 30.3 |
| | extravascular ($5mIV^-$) | 1.11 | 9.6 | 90.4 | 0.07 | 0 | 100 | 0.3 | 0 | 9.82 | 54.5 | 35.7 | *0.87* | | | | |
| **Spleen** | intravascular ($5mIV^+$) | 50.8 | 13 | 87 | 99.9 | 6.66 | 93.3 | 96.9 | 0.51 | 9.93 | 81.6 | 8.01 | *99.1* | 6.5 | 23.7 | 36.4 | 33.4 |
| | extravascular ($5mIV^-$) | 49.2 | 6.55 | 93.4 | 0.12 | 14.8 | 85.2 | 3.07 | 7.07 | 16.7 | 61 | 15.3 | *0.85* | | | | |
| **Lung** | intravascular ($5mIV^+$) | 95.4 | 7.56 | 92.4 | 99.3 | 1.53 | 98.5 | 88.4 | 0 | 7.74 | 76.2 | 16.1 | *99.1* | 4.47 | 16.3 | 41.2 | 38 |
| | extravascular ($5mIV^-$) | 4.64 | 5.06 | 94.9 | 0.67 | 2.08 | 97.9 | 11.6 | 0 | 0 | 4.55 | 95.5 | *0.94* | | | | |
| **Femoral marrow** | intravascular ($5mIV^+$) | 0.415 | 4.42 | 95.55 | 6.53 | 0.56 | 99.4 | 16.45 | 0.24 | 1.2 | 65.85 | 32.7 | *71* | 2.26 | 1.28 | 1.17 | 95.3 |
| | extravascular ($5mIV^-$) | 99.6 | 0.235 | 99.8 | 93.5 | 0.096 | 99.9 | 83.55 | 0.175 | 0.335 | 41 | 58.45 | *29* | | | | |



**Figure S6. Percent of SIVS-labeled neutrophils in tissues.** Results of four independent experiments, each performed on one adult rhesus macaque. Column groupings reflect the four labeling schedules, as displayed in **Figure 6C**. Time points represent the time before necropsy at which the intravascular stain was administered. The results for each organ are presented row-wise and are split into intravascular ($5mIV^+$) and extravascular ($5mIV^-$) neutrophils. In each group, the first column indicates the percentage of the tissue’s neutrophils in each gate (intra- or extravascular), and the other columns present each label class as a percentage of that gate. For example, $24^+4^-$ denotes cells carrying the 24-hour label but not the 4-hour label. For Animal 4, whose 5mIV label was a different antibody, the label classes are given for the whole tissue, pooled over both 5mIV gates as in the model fits (see Extended methods: Mathematical modeling, Section 4). Its gate shares, which were not used, are shown in grey. For Animal 1, the outlined splenic gate value was excluded from the fits (see Extended methods: Mathematical modeling, Section 1). The color encodes the percent values on a log scale from 0.1 to 100%, with white for zero.

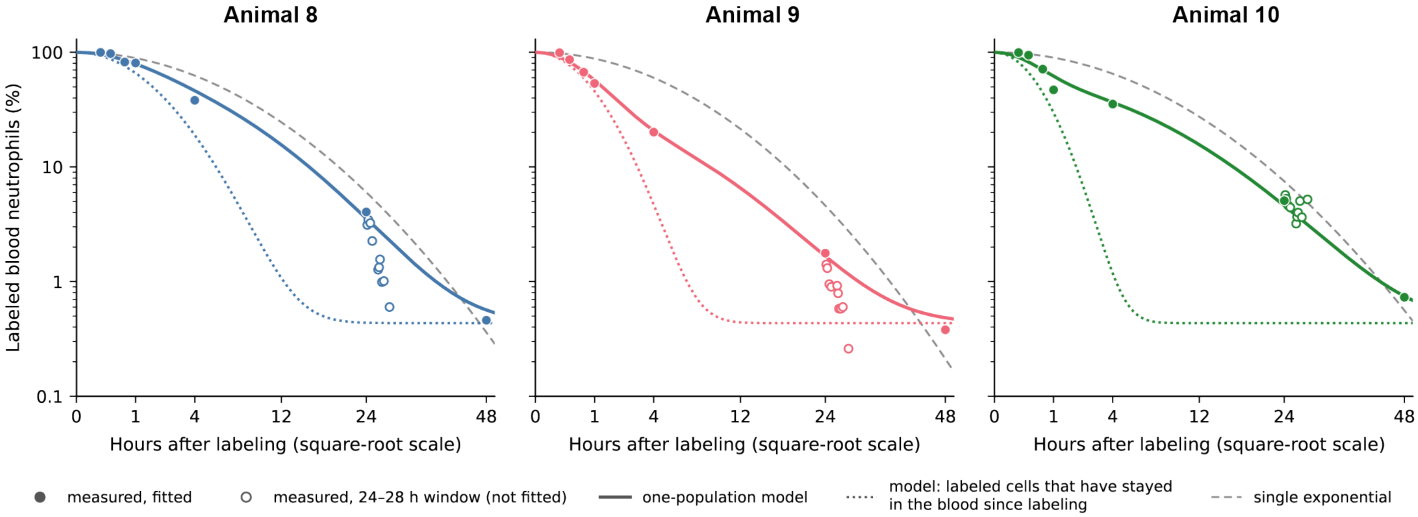



**Figure S7. One circulating population reproduces the biphasic blood-label decay.** Labeled share of circulating neutrophils (y-axis, log scale) against time after labeling (x-axis, square-root scale) for the three animals followed to 48 hours (**Figure 6D**). Filled symbols are the seven data points that each joint fit uses; open symbols are the densely-sampled 24–28-hour time points, excluded from the fits as detection-limit noise (see Extended methods: Mathematical modeling, Section 5). Solid lines display the one-population model, fitted jointly to that animal’s blood decay and to the tissue labeling data, with the assay background added. Dotted lines display the part of the model curve generated by labeled cells that have stayed in the blood since labeling, with the assay background added. The gap between solid and dotted lines is generated by labeled neutrophils that were marginated in tissue vasculature at the time of labeling and returned to circulation, or neutrophils that left the intravascular compartment and later returned. They form the slow phase. Grey dashed lines display the best single exponential through the same seven points.

| Target | Fluorophore | Clone | Vendor | Catalog No. | Amount (µL) |
|---|---|---|---|---|---|
| CD11b | BUV395 | ICRF44 | BD | 563839 | 2.5 |
| CD14 | BV785 | M5E2 | BioLegend | 301840 | 1.25 |
| CD177 | BB700 | Mem-66 | BD | 746069 | 0.5 |
| CD20 | BUV805 | 2H7 | BD | 612905 | 3.5 |
| CD20 | BB790 | 2H7 | BD (custom) | n/a | 0.01 |
| CD3 | RB780 | SP34-2 | BD | 755574 | 0.6 |
| CD3 | BUV805 | SP34-2 | BD | 568354 | 0.6 |
| CD4 | BV750 | SK3 | BD | 566355 | 0.5 |
| CD4 | BUV737 | SK3 | BD | 612748 | 0.625 |
| CD45 | BUV496 | D058-1283 | BD | 741185 | 1.25 |
| CD45 | BV421 | D058-1283 | BD | 740084 | 5 |
| CD62L | Ax680 | SK11 | Custom | n/a | 2.5 |
| CD64 | APC/Fire750 | 10.1 | BioLegend | 305036 | 2.5 |
| CD64 | PE/Cy7 | 10.1 | BioLegend | 305022 | 2 |
| CD66a-e | VioBlue | TET2 | Miltenyi | 130-119-851 | 0.5 |
| CD8 | BV711 | RPA-T8 | BioLegend | 301044 | 0.625 |
| CD8 | BV570 | RPA-T8 | BioLegend | 301038 | 0.1 |
| CD87 | BV750 | VIM5 | BD | 747032 | 6.25 |
| CXCR1 | Ax594 | 42705 | R&D | FAB330T | 5 |
| CXCR1 | PE | 5A12 | BD | 555940 | 5 |
| CXCR1 | PE | 42705 | R&D | FAB330P | 10 |
| ICAM1 | BV711 | LB-2 | BD | 740826 | 5 |
| ICAM1 | BV650 | LB-2 | BD | 740635 | 10 |
| NKG2a | PC7 | Z199 | Beckman Coulter | B10246 | 0.3125 |

**Table S1**. **Antibody panel used for *ex vivo* flow cytometry.** Column 6 specifies the volume (in microliters, µL) of antibody in 100 µL total staining volume. BD = BD Biosciences. R&D = R&D Systems.

| Tissue | Number of samples | Mean $5mIV^+$ (%) | Range $5mIV^+$ (%) |
| --- | --- | --- | --- |
| Femoral bone marrow | 5 | 7.80 | 0.42-16.45 |
| Humeral bone marrow | 5 | 8.75 | 0.485 - 16.55 |
| Iliac bone marrow | 1 | 0.55 | NA |
| Spinal bone marrow | 1 | 0.46 | NA |
| Axillary lymph node | 3 | 7.93 | 7.56 - 8.3 |
| Inguinal lymph node | 3 | 15.11 | 11.21 - 19 |
| Liver | 3 | 99.5 | 98.9 - 99.9 |
| Lung | 3 | 94.37 | 88.4 - 99.3 |
| Spleen | 3 | 82.53 | 50.8 - 99.9 |
| Whole blood | 3 | 99.93 | 99.8 - 100 |

**Table S2. Mean percentages of intravascular ($5mIV^+$) neutrophils across rhesus tissues**.

| Animal | DOB | Age at study (y) | Sex | Weight (kg) | Neutrophil localization experiment |
|---|---|---|---|---|---|
| 1 | 3/11/2011 | 11.8 | F | 5.2 | Tissue localization |
| 2 | 4/20/2011 | 11.9 | F | 6.5 | Tissue localization |
| 3 | 8/5/2016 | 7.4 | M | 11.4 | Circulating neutrophil kinetics<br>Tissue localization |
| 4 | 1/1/2018 | 6.6 | M | 8 | Circulating neutrophil kinetics<br>Tissue localization |
| 5 | 5/1/2015 | 9.3 | F | 6.5 | Circulating neutrophil kinetics |
| 6 | 1/1/2021 | 3.8 | F | 5.1 | Circulating neutrophil kinetics |
| 7 | 5/5/2019 | 5.4 | F | 6.2 | Circulating neutrophil kinetics |
| 8 | 7/15/2011 | 10 | M | 12.8 | Circulating neutrophil kinetics |
| 9 | 4/27/2006 | 15 | F | 8.2 | Circulating neutrophil kinetics |
| 10 | 8/5/2011 | 10 | F | 6.6 | Circulating neutrophil kinetics |
| 11 | 4/24/2008 | 13 | F | 7.4 | Circulating neutrophil kinetics |
| 12 | 4/10/16 | 6 | F | 7.1 | Circulating neutrophil kinetics |
| 13 | 4/23/2011 | 11 | F | 6.9 | Circulating neutrophil kinetics |
| 14 | 1/1/2016 | 6 | M | 8.9 | Circulating neutrophil kinetics |
| 15 | 7/18/2011 | 10 | M | 12.3 | Circulating neutrophil kinetics |
| 16 | 6/10/2013 | 9 | M | 12 | PET/CT tissue distribution |
| 17 | 1/1/2016 | 6 | F | 8.4 | PET/CT tissue distribution |
| 18 | 1/1/2011 | 10 | M | 12.6 | PET/CT tissue distribution |

**Table S3. Animal demographics.** DOB = date of birth. y = years. kg = kilograms. Column 6 specifies the experiment(s) reported in the manuscript in which each animal was studied.

| **Animal** | **Fast mode<br>[$t_{1/2}$ (h), weight]** | **Slow mode<br>[$t_{1/2}$ (h), weight]** | **Other modes** | **Mean stay in blood<br>(h)** | **Circulating cells from tissue vasculature<br>(1 h / 4 h / 24 h)** |
| --- | --- | --- | --- | --- | --- |
| 8 | 1.16, 26.1% | 5.27, 72.9% | 1.0% | 2.38 | 17.0% / 59.5% / 99.9% |
| 9 | 0.83, 69.5% | 5.18, 30.3% | 0.2% | 1.27 | 20.1% / 79.0% / 100% |
| 10 | 0.52, 44.4% | 6.43, 55.6% | <0.1% | 0.82 | 52.2% / 97.9% / 100% |

**Table S4. Exponential modes of the model-derived circulating-neutrophil kinetics curve.** Half-lives are from the eigenvalues of each fitted rate matrix (lowest model points). The weight is each mode’s share of the initial blood label, with every neutrophil in blood and tissue vasculature labeled at time zero and none in parenchyma. Mean stay in blood is $1/(k_{\text{loss}} + \sum_{\text{i}} k_{\text{in,i}})$. The last column presents, among labeled cells in the blood at that time, the share that came into the blood from tissue vasculature, whether marginated at labeling or having left the blood and returned.

| Animal | One population | Two populations | Gain | ΔAIC | ΔBIC | Blood RMS (one / two) |
|---|---|---|---|---|---|---|
| 8 | 349.018 | 334.954 | 14.06 | +27.94 | +81.34 | 0.122 / 0.134 |
| 9 | 352.800 | 337.363 | 15.44 | +26.56 | +79.97 | 0.105 / 0.110 |
| 10 | 356.509 | 343.782 | 12.73 | +29.27 | +82.68 | 0.128 / 0.124 |

**Table S5. One- versus two-population model.** $-2 \log L$ of the fitted optima and the change in each information criterion on moving from one population to two. Positive values favor one population. $k = 26$ and 47; n = 94 observations per fit. The model values are the fitted optima. The lowest model points lie 0.005–0.023 units lower, which changes the gains and criteria by at most 0.023 units. ΔAIC = Change in the Akaike Information Criterion. ΔBIC = Change in the Bayesian Information Criterion. RMS = Root-mean-square.

| Organ | Animal | P(extravasate) | Parenchymal time (h) | Dwell time per entry (h) | P(return to blood) |
|---|---|---|---|---|---|
| Lung | 8 | 0.0010<br>[2.2e-05, 0.0057] | 286<br>[62.2, ≥1000§] | 3.49<br>[0.15, 6.32] | 0.9991<br>[0.9944, ≥0.99999‡] |
| Lung | 9 | 0.0017<br>[0.0004, 0.0094] | 266<br>[55.9, ≥1000§] | 6.01<br>[4.48, 8.69] | 0.9984<br>[0.9906, 0.99999] |
| Lung | 10 | 0.0012<br>[≤1e-05‡, 0.0068] | 292<br>[63.5, ≥1000§] | 4.89<br>[≤0.011†, 7.20] | 0.9988<br>[0.9933, ≥0.99999‡] |
| Spleen | 8 | 0.088<br>[0.0016, ≥0.9999‡] | 2.29<br>[≤0.01§, 3.99] | 6.34<br>[3.31, 8.97] | 0.99998<br>[0.0005, ≥0.99999‡] |
| Spleen | 9 | 0.115<br>[0.0057, ≥0.9998‡] | 1.97<br>[0.018, 3.83] | 9.23<br>[6.77, 11.5] | 0.99998<br>[0.0008, ≥0.99999‡] |
| Spleen | 10 | 0.091<br>[0.0023, ≥0.9998‡] | 1.76<br>[0.013, ≥3.16†] | 6.81<br>[2.44, 9.50] | 0.99998<br>[0.0004, ≥0.99999‡] |
| Liver | 8 | 0.0018<br>[0.0006, ≥0.9993‡] | 1.49<br>[≤0.01§, 5.02] | 6.26<br>[3.62, 7.40] | 0.99999<br>[≤0.0007†, ≥0.99999‡] |
| Liver | 9 | 0.0057<br>[0.0017, 0.99998] | 1.48<br>[≤0.01§, ≥3.16†] | 9.07<br>[6.50, 12.1] | 0.9943<br>[0.0007, ≥ 0.99999‡] |
| Liver | 10 | 0.0064<br>[0.0006, ≥0.9993‡] | 1.44<br>[≤0.01§, 5.21] | 6.78<br>[2.48, 7.93] | 0.9936<br>[0.0003, ≥0.99999‡] |

**Table S6. Model-derived trafficking quantities.** Point estimates at the lowest model points. Brackets display the penalized profile-likelihood 95% confidence intervals $[\Delta(-2 \log L) \leq 3.84]$. Each row represents one fit. The animal whose blood decay values are used in the fit is indicated in column 2. The tissue data are common to all three animals. ‡ = Measurements for which the profile was still below the threshold at the largest (or smallest) probability that could be reached, either the end of the probability grid ($10^{-5}$, $1 - 10^{-5}$) or, for extravasation probabilities near 1, the largest value the rate bounds allow. The interval is open at that end. § = Limit at the end of the time grid. The interval is open at that end. † = Feasibility edge. The true limit lies further out. The pulmonary dwell time is not interpreted: its lower limit is a feasibility edge near zero in the fit to Animal 10 and 0.15 hours in the fit to Animal 8. Femoral marrow is omitted because its quantities were fitted to rates at their bounds. For additional details on the interpretation of the reported confidence intervals, see Extended Methods: Mathematical modeling, Section16.

| **Primary antibodies** | | | | | | | |
|---|---|---|---|---|---|---|---|
| **Target** | **Tissue labeled** | **Fluorophore** | **Clone** | **Conc.** | **Vendor** | **Catalog No.** | **Organ(s)** |
| Alpha-Smooth Muscle Actin (αSMA) | Smooth muscle cells, myofibroblasts (arteries) | AF700 | 1A4 | 4 μg/mL | Thermo Fisher Scientific | 56976082 | Spleen, Liver, Bone Marrow |
| CD163 | Macrophages | n/a | D6U1J | 1μg/mL | Cell Signaling Technology | 93498S | Spleen |
| CD20 | B cells | Ef615 | L26 | 4 μg/mL | Thermo Fisher Scientific | 42-0202-82 | Spleen |
| CD3 | T cells | AF700 | UCHT1 | 0.2 mg/ml | BD Biosciences | 561027 | Spleen |
| CD31 | Endothelial cells | n/a | ERP3094 | 0.01 mg/ml | Abcam | AB279331 | Spleen, Lung |
| Cytokeratin 19 (KRT19) | Bile ducts | n/a | A53-B/A2.26 (Ks19.1) | 0.2 mg/ml | Thermo Fisher Scientific | MA5-12663 | Liver |
| Myeloperoxidase (MPO) | Neutrophils | n/a | ERP20257 | 0.09 μg/mL | Abcam | AB208670 | Spleen |
| Myeloperoxidase (MPO) | Neutrophils | n/a | ERP20257 | 0.448 μg/ml | Abcam | AB208670 | Liver, Lung, Bone Marrow |

| **Secondary antibodies** | | | | | | | |
|---|---|---|---|---|---|---|---|
| **Target** | **$2^{ary}$ for** | **Host** | **Fluorophore** | **Conc.** | **Vendor** | **Catalog No.** | **Organ(s)** |
| Rabbit IgG (H +L) | CD3, MPO | Goat | AF700 | 5 μg/mL | Thermo Fisher Scientific | A21038 | Spleen |
| Rabbit IgG (H+L) | MPO | Goat | AF555 | 5 μg/mL | Thermo Fisher Scientific | A21428 | Liver, Bone Marrow |
| Mouse IgG (H+L) | KRT19 | Goat | AF594 | 5 μg/mL | Thermo Fisher Scientific | A11005 | Liver |
| Rabbit IgG (H+L) | MPO | Goat | AF594 | 5 μg/mL | Thermo Fisher Scientific | A11012 | Spleen, lung |
| Mouse IgG1 | SIVS 24hIV | Goat | AF647 | 5 μg/mL | Thermo Fisher Scientific | A21240 | Lung, Bone marrow, Liver |
| Mouse IgG2a | SIVS 5mIV | Goat | AF488 | 5 μg/mL | Thermo Fisher Scientific | A21131 | Lung |

**Table S7. Antibodies used for confocal microscopy.** Conc. = Antibody concentration in staining reaction.

### Extended methods: Mathematical modeling

#### 1. Data entering the analysis

Two types of measurements entered the analysis. First, the decay of the blood label: the percentage of circulating neutrophils carrying the SIVS label as a function of time after the labeling infusion, measured in 13 animals (108 measurements in total). Second, the tissue label combinations: the percentages of neutrophils in liver, spleen, lung and femoral bone marrow carrying each combination of labels, from four SIVS experiments, each in a different animal (Animals 1–4). Two of these animals (Animals 3 and 4) were also among the 13 in which blood decay was measured. Labels were infused (i) 48 hours, (ii) 24 hours, (iii) 24 hours and 4 hours, or (iv) 12 hours and 2 hours before necropsy (**Figure 6C**). Every experiment that involved tissue sampling included a further intravascular label 5 minutes before necropsy (5mIV), which separates intravascular ($5mIV^+$) from extravascular ($5mIV^-$) neutrophils. In Animal 2 (24 hours, 4 hours, and 5 minutes SIVS experiment), for example, neutrophils were classified into eight combinations of the 24-hour label, the 4-hour label and the 5mIV gate.

One tissue observation was excluded from the fits: The 5mIV gate from Animal 1, in which labeling was performed 48 hours and 5 minutes before necropsy (see Extended methods: Mathematical modeling, Section 16, for a detailed explanation).

#### 2. Descriptive fits to the blood decay

To obtain an overview of the blood label decay, each animal’s measurements were described by a single and by a double exponential,

$$y(t) = 100\, e^{-t/\tau}, \qquad y(t) = 100\left[f\, e^{-t/\tau_1} + (1 - f)\, e^{-t/\tau_2}\right], \tag{1}$$

with the amplitude fixed at 100% at $t = 0$, so that the two descriptions have either one free parameter ($\tau$) or three ($f$, $\tau_1$, $\tau_2$). Fitting used unweighted least squares (SciPy curve_fit). The two descriptions were compared by the corrected Akaike (AICc) and the Bayesian (BIC) information criteria,

$$\mathrm{AICc} = n \ln \frac{\mathrm{RSS}}{n} + 2k + \frac{2k(k+1)}{n-k-1}, \qquad \mathrm{BIC} = n \ln \frac{\mathrm{RSS}}{n} + k \ln n, \tag{2}$$

where RSS is the residual sum of squares over $n$ points and $k$ the number of free parameters. Half-lives are $\tau \ln 2$. The same comparison, with a three-exponential description added, was applied to all 13 animals, pooled ($n = 108$), and to the eight animals that are individually better described by a single exponential, pooled ($n = 42$). The second pooled set separates the effect of pooling from heterogeneity within animals, since these animals show no second timescale individually. Note that this particular analysis is purely descriptive. This analysis uses each animal’s full series, including the densely sampled 24 to 28-hour window that the compartmental fits exclude (see Extended methods: Mathematical modeling, Section 5).

#### 3. The compartmental model

The neutrophil population is represented by a circulating blood pool $B$ and, for each tissue $i$ (liver, spleen, lung, femoral marrow), a vascular (marginated) compartment $V_i$ and a parenchymal (extravascular) compartment $T_i$, connected by first-order transitions:

$$\frac{dB}{dt} = k_{\mathrm{prod}} - \left(k_{\mathrm{loss}} + \sum_i k_{\mathrm{in},i}\right) B + \sum_i k_{\mathrm{vex},i}\, V_i, \tag{3}$$

$$\frac{dV_i}{dt} = k_{\mathrm{in},i}\, B - \left(k_{\mathrm{extra},i} + k_{\mathrm{vex},i}\right) V_i + k_{\mathrm{ret},i}\, T_i, \tag{4}$$

$$\frac{dT_i}{dt} = k_{\text{extra},i}\, V_i - \left(k_{\text{ret},i} + k_{\text{td},i}\right) T_i + \delta_{i,\text{BM}}\, k_{\text{prod,bm}}. \tag{5}$$

Here, $k_{\text{in}}$ is the rate of entry from the blood into the tissue vasculature; $k_{\text{extra}}$ is the rate of crossing into the parenchyma; $k_{\text{ret}}$ is the rate of return from the parenchyma to the vasculature; $k_{\text{vex}}$ is the exit rate from the vasculature to the blood; $k_{\text{td}}$ is the rate of death or terminal retention in the parenchyma; $k_{\text{loss}}$ is irreversible egress from the blood to sites the model does not represent explicitly; $k_{\text{prod}}$ describes the release of newly produced neutrophils into the blood; and $k_{\text{prod,bm}}$ describes production within the marrow parenchyma ($\delta_{i,\text{BM}} = 1$ for the marrow and 0 otherwise). With four tissues, the model has $5 \times 4 + 3 = 23$ parameters. The model assumes that there is no proliferation in the blood or the tracked tissues.

Writing the state as $x = (B, V_1, \ldots, V_4, T_1, \ldots, T_4)$, the differential equation describing the system’s evolution reads $dx/dt = Ax + b$, with $A$ the rate matrix and $b$ the production vector. Before the first label, the system is at steady state, $x^* = -A^{-1}b$, and between labeling events it evolves as

$$x(t) = e^{At}\, x(0) + A^{-1}(e^{At} - I)b. \tag{6}$$

The time evolution can be computed with the matrix exponential, so that no numerical integration is required.

All transition rates were bounded to $[10^{-4}, 100]\ \text{h}^{-1}$ and $k_{\text{loss}}$ to $[10^{-5}, 1]\ \text{h}^{-1}$. A rate that was fitted on a bound represents a quantity the data does not determine (see Extended methods: Mathematical modeling, Section 12). Because every observable is a ratio of cell numbers, the overall production scale is arbitrary and only $k_{\text{prod,bm}}/k_{\text{prod}}$ is identified, so the model has 22 identified parameters rather than 23 (the two-population variant 43 rather than 44).

#### 4. Labels and predicted observables

Labeled cells are tracked by splitting the state into label classes, one for each combination of labels a cell can carry. That means, two classes of combinations after one label and four after two. Every class evolves with the same rate matrix $A$, and production $b$ enters only the class that carries no label, since newly produced neutrophils have not been exposed to antibody. At each infusion, every cell in $B$ and in every $V_i$ moves to the class that adds the new label, while cells in parenchyma keep their class: a label marks the neutrophils present in a vascular space at the moment of infusion. The animals from which tissues were sampled are assumed to be at steady state before the first label.

Five minutes before necropsy, cells in $B$ and in every $V_i$ are assigned to the $\text{5mIV}^+$ gate and cells in every $T_i$ to the $\text{5mIV}^-$ gate. The system is then propagated through the 5-minute window with these assignments kept, so cells produced during the window, and cells returning from parenchyma to vasculature during it, count as $\text{5mIV}^-$. Tissue samples are assumed to contain vascular and parenchymal cells, $V_i + T_i$ but not blood. Composition values were used only where the gate compartment held more than 1% ($\text{5mIV}^+$) or 0.1% ($\text{5mIV}^-$) of the tissue’s neutrophils.

In Animal 4 (12 hours and 2 hours experiment), the 5mIV label was applied as a different antibody. In the marrow of that animal, it marked 71% of neutrophils as intravascular, compared to 0.4–16.5% in the other three experiments. Its 5mIV gate fractions were therefore not fitted. Rather, its label compositions were pooled over the gate, as compositions of the whole tissue sample:

$$c_k = f^+ c_k^+ + f^- c_k^-, \tag{7}$$

where $c_k^{\pm}$ is the share of label class $k$ among the $\text{5mIV}^+$ or $\text{5mIV}^-$ cells and $f^{\pm}$ the share of the sample in that gate, measured for the observations and predicted for the model. Pooling sums the two gates, so the observed $c_k$ is the label composition of the whole sample and does not depend on how the gate antibody divided the cells between them. The fits therefore use 11 gate fractions: the 48-hours, 24-hours, and 24 hours and 4 hours experiments with Animals 1, 3, and 2, respectively, without the excluded splenic value (see Extended methods: Mathematical modeling, Sections 1 and 16) and 76 composition values: 14, 14 and 32 from those three experiments and 16 pooled values from Animal 4 (12 hours and 2 hours experiment).

We also assessed how counting cells that enter the blood or a tissue vasculature during the final 5-minute window as $5mIV^+$ instead would alter the results. The biological motivation behind this is that antibodies still present in plasma could label them. Re-optimizing locally changed the fit by less than 0.6 units of $-2 \log L$, the pulmonary quantities by less than 0.6%, the dwell times by less than 4% and the splenic parenchymal time by less than 6%. The hepatic parenchymal time, which the data bound only from above, moved from 3.1 to 3.5 hours, within the range the profiles allow (see Extended methods: Mathematical modeling, Section 16).

For the blood decay experiments, every neutrophil in $B$ and in each $V_i$ is labeled at $t = 0$, since the infusion reaches the tissue vasculature as well as the blood. The labeled share of blood, $p(t) = 100\ B_{\text{lab}}(t)/B^*$, is computed with the same propagation and mapped onto the measured scale as

$$y(t) = c_0 + (100 - c_0)\, p(t)/100, \qquad c_0 = 0.433\%, \tag{8}$$

where $c_0$ is an additive assay background estimated by a mixed-effects fit of the raw data.

#### 5. Fitting

A densely sampled 24 to 28-hour window, over which the implied label decay rates fluctuate between 0 and 1.9 $h^{-1}$ and include physically impossible negative values in all three animals, was treated as detection-limit noise and excluded from the compartmental fits. It is retained in the descriptive analysis (exponential fitting) and shown as open symbols in **Figure 6B**. Three animals (Animals 8, 9 and 10) had blood decay measured for 48 hours with enough density to resolve the slow phase. Because their early labeled fractions differ substantially (47–81% at 1 hour), each was fitted separately, jointly with the shared tissue data, rather than as a population-averaged blood curve, as this would misstate the size of the recirculating reservoir on which each tissue fit operates. Each fit comprises 94 measurements: 7 blood time points, 11 intravascular ($5mIV^+$) gate fractions and 76 label-composition percentages. The 87 tissue values are the same in all three fits and only the 7 blood points differ, so agreement between the three fits measures the sensitivity of a quantity to the assumed blood input.

#### 6. Fitting objective

The measurements fall into three blocks that differ in number and natural scale: blood decay ($\beta = \text{b}$), the 5mIV gate fractions (g) and the label compositions (c). An unweighted sum of squares would let the tissue data dictate the fit, so each block was given its own error variance, profiled out analytically. The quantity minimized is

$$-2\log L = \sum_{\beta \in \{b,g,c\}} n_\beta \ln \frac{\max\left(\text{SS}_\beta, n_\beta f_\beta^2\right)}{n_\beta} + \text{const}, \tag{9}$$

where $n_\beta$ is the number of measurements in block $\beta$ and $\text{SS}_\beta$ its residual sum of squares. Each block is thus scored against its own typical variation, and no weights are chosen arbitrarily. Blood residuals are taken on the log scale, $\ln y_{\text{pred}} - \ln y_{\text{obs}}$, because the labeled fraction falls from about 100% to well under 1%. Tissue residuals are given in percentage points. The floors $f_{\text{b}} = 0.005$ (log scale) and $f_{\text{g}} = f_{\text{c}} = 0.05$ percentage points keep a block that happens to fit almost perfectly from being assigned a vanishing variance and dominating the fit. Note, however, that the same mechanism can have a consequence in the opposite direction: a block the model cannot reproduce is assigned a large error variance and thereby stops constraining the fit. With the excluded splenic gate value from Animal 1 (see Extended methods: Mathematical modeling, Sections 1 and 16) the gate block’s root-mean-square residual was 14.7–23.2 percentage points; without it, 4.4–4.5, close to the replicate spread of roughly 3 percentage points.

#### 7. The marginated-to-circulating ratio

The labeling data barely constrains how neutrophils divide between the circulating pool and the tissue vasculature, so that partition was supplied from outside the labeling experiments, as a prior on the steady-state ratio $m = \sum_i V_i^* / B^*$. The term

$$P(m) = \left(\frac{\ln m - \ln m_0}{\sigma}\right)^2, \qquad m_0 = 1,\ \sigma = 0.8, \tag{10}$$

was added to $-2 \log L$; it corresponds to a log-normal prior with median 1 that places 95% of its mass between about 0.21 and 4.8. The median and spread match the classical human measurements, in which the blood granulocyte pool divides roughly evenly between circulating and marginated pools with a standard deviation nearly half the mean (PMID: 13684959 and PMID: 13684958). Unfortunately, comparable measurements do not exist for macaques. The constraint applies to the four tracked tissues only, whereas the physiologic marginated pool spans every vascular bed. Estimates that place most of it in spleen, liver and lung (PMID: 3975568) support treating the tracked tissues as its bulk. The three fits produced ratios of 0.91, 1.00 and 2.59, with the prior contributing 0.01, 0.00 and 1.41 units to the objective. In which tissue the marginated pool is located is not determined by the data (see Extended methods: Mathematical modeling, Section 16). In an earlier analysis that retained the 48-hour splenic gate value, replacing the prior by hard bounds of 0.3 and 3 changed the fit to the data by less than 0.05 units and the point estimates of the derived quantities by at most 4.5% (see Extended methods: Mathematical modeling, Section 16).

#### 8. Optimization

Finding the best-fitting parameters is a search in a 23-dimensional space whose objective has many shallow local minima besides its deepest ones, so a fitting procedure that walks downhill from one starting guess can come to rest in a merely local optimum. The fit is therefore a population-based search on logarithmic parameter scales, so that a given proportional change in a rate counts the same whether the rate is small or large. We apply a similar search strategy as in our signaling pathways analysis software Simmune (PMID: 22286385). Initial populations are drawn by randomized Sobol low-discrepancy sampling over the bounded log-parameter domain, so that no region is overlooked at the outset, followed by generations of Gaussian proposals drawn from the running population covariance (population 512, 100 generations per restart). Only the best candidates seed the next generation, and the very best is always retained, so the search never regresses. The best member of each restart was then refined by a bound-constrained quasi-Newton (L-BFGS-B) polish, repeated from its own output until a pass no longer improved the objective. The estimate for a model is the best of 24 such restarts, and the spread of the best objective across restarts is a measure of convergence.

Where restarts were started from an existing solution rather than from Sobol sampling, only half of them were seeded and the rest started cold. Also, each available seed was given its own restarts rather than being placed in a common initial population. The reason is that a seed present in every restart’s initial population dominates it, so the restarts agree closely while exploring nothing. That means that their agreement can no longer serve as a measure of convergence.

#### 9. The two-population variant

To test whether the biphasic blood decay requires kinetically distinct circulating populations, each blood input was refitted with two non-interconverting populations, A and B. Each is a complete copy of the model described in Extended methods: Mathematical modeling, Section 3, with its own blood, vascular and parenchymal compartments and its own five rates per tissue. Production into the blood and into the marrow parenchyma is split between them, a share $f_A \in [0.01, 0.99]$ is assigned to population A and the rest to B. $k_{\text{loss}}$ is shared, leading to 44 parameters overall. Every observable is the sum over the two populations, since neither flow cytometry nor imaging can tell which population a cell belongs to, and the prior described in Extended methods: Mathematical modeling, Section 7, applies to the combined ratio. To remove the label symmetry between A and B, the effective blood clearance rate of A, $k_{\text{eff}} = k_{\text{loss}} + \sum_i k_{\text{in},i}\,(1 - P_{\text{ret},i})$ with $P_{\text{ret},i}$ from Extended methods: Mathematical modeling, Section 10, was constrained not to fall below that of B. The one-population model is obtained as the limit $f_A \rightarrow 1$, so the two models are nested and the larger must, therefore, fit at least as well. The models were compared by information criteria,

$$\text{AIC} = -2\log L + 2k, \qquad \text{BIC} = -2\log L + k \ln n, \tag{11}$$

with $n = 94$ and $k = 26$ or 47 for one or two populations, counting the three profiled block variances. Subtracting the one redundant production-scale parameter present in both shifts the two criteria by a constant and leaves their difference unchanged. The two-population fits were started both cold and from the one-population solution, using the seeding scheme described in Extended methods: Mathematical modeling, Section 8.

#### 10. Derived quantities

Because most individual rate constants are not identifiable, results are reported as derived quantities that follow a single neutrophil entering a tissue’s vasculature from the blood until it returns to the blood or dies, possibly crossing between vasculature and parenchyma several times. Writing $a$, $b$, $c$, $d$ for that tissue’s $k_{\text{extra}}$, $k_{\text{vex}}$, $k_{\text{ret}}$ and $k_{\text{td}}$, and $D = ad + b(c + d)$, we obtain

$P(\text{extravasate}) = \frac{a}{a+b}$ probability that an entering cell crosses into the parenchyma,

$P(\text{return to blood}) = \frac{b(c+d)}{D}$ probability that it eventually returns to the blood rather than dying,

$\text{dwell time} = \frac{a+c+d}{D}$ total time in the tissue per entry,

$\text{parenchymal time} = \frac{a+b}{D}$ total parenchymal time per extravasating cell.

None of these contains the entry rate $k_{\text{in}}$, so none depends on how many cells a tissue receives. Totals over all visits are reported rather than the single-visit residence times $1/(a + b)$ and $1/(c + d)$, because rapid exchange between a tissue’s vascular and parenchymal compartments leaves the single-visit times unidentifiable toward short values whereas the totals remain identifiable.

#### 11. Confidence intervals

Confidence intervals were obtained by profile likelihood. Each derived quantity is a ratio of two expressions that are each linear in any one of the tissue’s rates, so as a function of that rate alone it is linear-fractional and can be inverted in closed form. A chosen value is therefore imposed by treating one rate as dependent and re-optimizing all others. The dependent rate is chosen among $k_{\text{extra}}$, $k_{\text{vex}}$ and $k_{\text{td}}$. $P(\text{extravasate})$ does not contain $k_{\text{td}}$ so that pairing is excluded. The quantity is varied over 33 points spaced logarithmically (probabilities, on the logit scale) across its structurally reachable range, plus 12 points around the estimate. Each point is re-optimized from several starts: (i) its already solved neighbors, (ii) the fitted optimum, (iii) the solutions of the other fits, (iv) a pool of earlier solutions, and (v) random perturbations of these. After this outward pass, the grid is swept upward and downward, re-solving each point from the neighbor just visited, until a sweep improves nothing, because a scan that continues from one side only can follow a branch several units above the true profile. Threshold crossings are refined by bisection.

The 95% confidence region is the set over which the profile rises by no more than 3.84 above its lowest value, corresponding to the 95th percentile of the $\chi^2$ distribution with one degree of freedom. Where this region is disconnected, the component containing the estimate is reported as the interval and any other is reported separately. For no profile in the reported model did we find a detached component. The profiles found points 0.005, 0.016, and 0.023 units below the fitted optima of the three fits. These lowest points are used as the point estimates. A scan that beats its own optimum by more than one unit would indicate a fit that had not converged and would require a refit. Because the prior described in Extended methods: Mathematical modeling, Section 7, is part of the objective, the intervals are, strictly speaking, penalized-likelihood intervals. Three kinds of limit are not likelihood crossings and are marked in **Table S6**: (i) a limit at the largest or smallest probability the profile could reach, (ii) a limit at the end of the scanned time range (0.01 or 1000 hours), and (iii) a limit beyond which the pinned value can no longer be realized by the remaining rates. In each case, the real interval would extend at least that far.

#### 12. Reported quantities

A quantity is reported only when it is determined by the data rather than determined by parameter bounds. Each rate fitted to a bound was displaced a decade beyond it and the derived quantities recomputed. The rate on bounds were the hepatic and splenic entry rates and the marrow exit and return rates in all three fits; the pulmonary return rate and the splenic death rate in two fits; and the marrow entry rate, the hepatic return rate, and the untracked egress rate in one fit. Displacing them changed the reported quantities by at most 2.6% (the pulmonary parenchymal time). None of the reported quantities contain an entry rate, so the entry rates fitted to their lower bounds do not affect them. For the femoral bone marrow, the entry rate was fitted to its lower bound in one fit and the exit and return rates on theirs in all three, so no marrow quantity is reported. For the liver and spleen, extravasation and return probabilities are reported in **Table S6** only, because their confidence intervals span most of the unit interval.

#### 13. Model without parenchymal return

To test whether neutrophils return from the parenchyma to the vasculature, the return rate $k_{\text{ret}}$ was fixed at zero in the liver, spleen and lung (23 free parameters against 26). This raised $-2 \log L$ by 0.34, 0.04 and 0.02 units in the three fits, so the model without parenchymal return is preferred by AIC (by 5.7–6.0 units) and BIC (by 13.3–13.6 units). The data therefore does not require return from the parenchyma in these organs, although they cannot exclude it.

#### 14. Software and reproducibility

Modeling/fitting was implemented first in C++ for a basic model (one population, no excluded data) and then translated to Python for easy modifiability with the help of Claude Opus 4.8. All profiling code was generated by Claude and checked by the authors. The packages used were NumPy; SciPy for the matrix exponential, optimization, curve fitting, and Sobol sequences; pandas; and matplotlib. Parallel evaluation was done through the standard multiprocessing library and BLAS/LAPACK threads set to one per worker. The complete code, data, cached fits and per-result scripts are provided as a reproducibility package. Every modeling table, figure and number reproduces from the cached results, and a verification script checks that the stored parameter vectors and profile points reproduce their recorded objectives. The package also gives the configurations for re-running the fits and the profile scans, which are substantially more expensive, since each profile grid point is a full constrained re-optimization.

#### 15. Residence times from the labels

Extravascular residence times were also estimated from the labels alone, without the compartmental model. For their derivation, consider an extravascular compartment at steady state that receives cells at a constant rate $F$. A cell that arrived $u$ hours ago is still present with probability $S(u)$, the survival function of the residence time, so the mean residence time is $\tau = \int_0^\infty S(u)\,du$ and the compartment holds $F\tau$ cells. Two facts make the estimate possible. First, an infused label marks only neutrophils that are in a vascular space at the moment of infusion, so an extravascular ($5mIV^-$) neutrophil carrying the label given $t_h = 4$ hours before necropsy must have crossed into the parenchyma during those 4 hours. Second, the share $R$ of the compartment’s cells that arrived within the last 4 hours is limited by the inflow: of the $F\,du$ cells that arrived in a short interval $du$, $u$ hours before necropsy, $FS(u)\,du$ are still present, so

$$R = \frac{1}{F\tau}\int_0^{4\,\mathrm{h}} F\,S(u)\,du = \frac{1}{\tau}\int_0^{4\,\mathrm{h}} S(u)\,du \leq \frac{4\,\mathrm{h}}{\tau}, \tag{12}$$

because $S(u) \leq 1$. Writing $s$ for the labeled share of the extravascular cells, the first fact gives $s \leq R$, and together

$$\tau \leq \frac{4\,\mathrm{h}}{s} \quad \text{regardless of what distribution of residence times is assumed.} \tag{13}$$

However, a lower limit needs an assumption about how cells leave. If every cell leaves at the same constant rate $1/\tau$, whatever time it has already spent in the compartment, as in a well-mixed compartment, then a cell that arrived $u$ hours ago is still present with probability $S(u) = e^{-u/\tau}$, and

$$R = \frac{1}{\tau}\int_0^{4\,\mathrm{h}} e^{-u/\tau}\,du = 1 - e^{-4\,\mathrm{h}/\tau}. \tag{14}$$

In words, this means: the cells present at necropsy arrived at times spread back into the past, and each earlier cohort has been thinned by departures; the more, the longer ago it arrived. With a constant exit rate the surviving fraction of a cohort that arrived $u$ hours ago is $e^{-u/\tau}$. At steady state, the time the cells present have already spent in the compartment is therefore itself exponentially distributed with mean $\tau$, a fraction $e^{-4\mathrm{h}/\tau}$ of them has been there longer than 4 hours, and the rest, $R$, arrived within the last 4 hours. For a residence time of 4 hours, $R = 63\%$; for 2 hours, 86%; for 80 hours, only 4.9%. The labeled share is smaller than $R$ by the fraction of recruited cells that carried the label, which lies between $L_{\min}$, the lowest labeled share of the recruiting source during the 4 hours, and 1. Thus $L_{\min}R \leq s \leq R$, and solving equation (14) for $\tau$ gives

$$-\frac{4\,\mathrm{h}}{\ln(1-s/L_{\min})} \leq \tau \leq -\frac{4\,\mathrm{h}}{\ln(1-s)} \text{ for a constant exit rate.} \tag{15}$$

For the liver, for example, $s = 64.3\%$ gives $\tau \leq 6.2$ hours for any distribution and, with $L_{\min} = 97.1\%$, $\tau = 3.7–3.9$ hours for a constant exit rate. The same reasoning limits the share of extravascular cells that arrived within the window, $s \leq R \leq s/L_{\min}$.

We used the 4-hour label of Animal 2 (24 hours and 4 hours experiment) and two candidate sources. For the organ’s own vascular pool, $L_{\min}$ was its 4-hour-labeled share at necropsy (97.1% liver, 91.5% spleen, 83.9% lung), assuming that this share declines steadily after labeling. For the blood, the labeled share $L(t)$ is known from the measured decay curve of each of the nine animals sampled at 4 hours (interpolated log-linearly), and $\tau$ was found numerically from

$$s = \frac{1}{\tau} \int_0^{4\,\mathrm{h}} L\,(4\,\mathrm{h} - u)\, e^{-u/\tau}\, du. \tag{16}$$

Since this share is not monotone in $\tau$, all solutions were kept. The calculation assumes steady state, one extravascular compartment per organ recruited from the blood or from the organ’s vasculature, no return to the vasculature, and that $5mIV^-$ neutrophils are extravascular (see Extended methods: Mathematical modeling, Section 16).

#### 16. Additional details on the modeling results

This note provides additional details regarding the modeling results and the residence times estimated from the SIVS labels. Throughout, the three fits are named by the animal whose blood decay each uses. All three share the same 87 tissue observations, and each adds that animal’s seven blood observations.

##### The 48-hour splenic 5mIV gate

The model is at steady state before labeling, so it predicts one intravascular fraction per tissue for every experiment. The spleen reads 50.8% $5mIV^+$ in Animal 1, compared to 99.9% and 96.9% in the two other experiments stained with the same antibody. No model solution can satisfy both. In the fits that include this value, the gate block is fitted to a root-mean-square residual of 14.7–23.2 percentage points. This causes the fits to reproduce none of the twelve gate fractions well. Any solution that does reproduce the other eleven leaves this one about 46–49 points off (46.0–46.8 in the model presented here). That single residual then makes up about 91–92% of the gate block’s sum of squares. It therefore inflates the block’s profiled variance and practically removes the gate data’s influence on the fit. Without the value, all three fits reproduce the gate to 4.4–4.5 percentage points and the blood to a root-mean-square log residual of 0.12, 0.11 and 0.13 (0.17, 0.11 and 0.33 with it). This comes at the cost of a somewhat worse fit to the label compositions (9.7–10.1 against 7.7–9.3 percentage points). Therefore, the 5mIV gate from this animal was treated as an outlier and excluded. Objectives with and without the value are not comparable, because they score different data. Whether the sample properties reflect processing, perfusion or a genuine difference in that animal’s spleen cannot be decided from one animal. The four splenic label compositions of the same sample were retained.

##### Where the two timescales of the blood curve come from

Pooling animals produces a curve that is resolved as two timescales even when no individual animal shows more than one timescale. The pooled decay of the eight animals that are individually better described by a single exponential (half-lives 1.3 to 7.2 hours; 42 points) is better described by two exponentials than by one ($\Delta$AICc = 6.6; 54% at 1.43 hours and a slow component of 8.81 hours). A third exponential does not improve on two ($\Delta$AICc = +5.0). The composite of all 13 animals (108 points) behaves the same way, with $\Delta$AICc = 34.6 in favor of two exponentials over one (**Figure S5**) and +4.4 against a third exponential. In both cases, the pooled curve is a mixture of the individual animals’ decays. Note that two is the number of timescales the sampling resolves and may not be the number of populations that are actually present.

Within one animal, the one-population model can produce two timescales due to exchange of the circulation with the marginated pools. Each fitted model has nine compartments, so its blood label curve is, in principle, a sum of nine exponentials. **Table S4** gives the dominant ones, with the label placed as an intravascular infusion places it (every neutrophil in the blood and in the tissue vasculature labeled at time zero, none labeled in the parenchyma). In every fit, two modes carry at least 99% of the label: a fast mode with a half-life of 0.52–1.16 hours and a slow mode with a half-life of 5.18–6.43 hours. The slow mode is produced by labeled cells that enter the blood from the marginated pools. A labeled cell’s stay in the blood lasts 2.38, 1.27 and 0.82 hours on average in the three fits, so the share of labeled blood cells that have stayed in the blood since labeling falls quickly. By 4 hours, 59.5%, 79.0% and 97.9% of the labeled cells in the blood had come from tissue vasculature: 38.6%, 64.8% and 82.4% had been marginated at the time of labeling and 20.9%, 14.2% and 15.5% had left the blood and returned. By 24 hours, essentially all had (**Table S4** and **Figure S7**).

In these fits, the marginated pool sits mostly in the pulmonary vasculature (0.53, 0.94 and 2.59 times the circulating pool), with a further 0.38 in the marrow vasculature in the fit to Animal 8. Where cells are cleared also differs between fits: in the fit to Animal 8, 60% of cells leaving the blood enter the marrow, where they are predicted to die, whereas in the fits to Animals 9 and 10, 77% and 53% leave by the untracked global egress route. The data do not determine either location. In one-population fits, the pool sat in the lung or marrow vasculature, or, with a labeling-efficiency parameter, in the spleen, and in two-population fits in the liver or spleen, at a cost of a few units of $-2 \log L$.

Because each fit must satisfy the tissue data and the blood label decay at the same time, it can follow the blood points less closely than a description of the blood alone. **Table S8** compares the model (joint fit) with descriptions of the same seven blood points by a single and by a double exponential (amplitude fixed at 100% at time zero, as in Extended methods: Mathematical modeling, Section 2). The model follows the points far more closely than any single exponential, and about as closely as a double exponential fitted to the blood alone for Animals 9 and 10. For Animal 8, its residual is 3.4 times that of the double exponential. The blood-only components differ from those of **Figure 6B**, which use each animal’s full series of 17 points, including the ten points sampled densely between 24.2 and 28 hours that the joint fits omit.

| Animal | Single exponential<br>$t_{1/2}$, RMS | Double exponential<br>fast % at $t_{1/2}$, slow $t_{1/2}$, RMS | ΔAICc<br>double - single | Model joint fit<br>RMS |
|---|---|---|---|---|
| 8 | 5.92 h, 0.263 | 65% at 1.87 h, 7.69 h, 0.036 | −16.6 | 0.122 |
| 9 | 5.40 h, 0.633 | 91% at 1.37 h, 10.6 h, 0.081 | −17.5 | 0.105 |
| 10 | 6.42 h, 0.393 | 55% at 0.56 h, 7.99 h, 0.121 | −5.3 | 0.128 |

**Table S8. Blood-only descriptions against the joint fit.** Root-mean-square (RMS) residuals on the log scale over the seven blood points each joint fit uses. The model’s residuals include the 0.433% assay background added to its predictions.

The apparent decay rate between consecutive samples is given in **Table S9**. For a mixture of decaying exponentials with non-negative weights, the instantaneous rate $-\Delta\ln(y)/\Delta t$ equals the weighted mean of the component rates and can only fall. However, the observed rate rises between consecutive intervals twice in Animal 8 and, substantially, twice in Animal 10, where it climbs from 0.32 to 1.25 $h^{-1}$ over the first hour (a third rise in Animal 10, from 0.095 to 0.097 $h^{-1}$, is within noise). Such rises must be measurement noise. The model’s rate falls throughout, as it must for any model of this class, with one or with two populations.

| | 0.17–0.33 h | 0.33–0.67 h | 0.67–1 h | 1–4 h | 4–24 h | 24–48 h |
|---|---|---|---|---|---|---|
| Animal 8, observed | 0.146 | 0.510 | 0.055 | 0.250 | 0.112 | 0.091 |
| Animal 8, model | 0.243 | 0.233 | 0.221 | 0.180 | 0.128 | 0.077 |
| Animal 9, observed | 0.837 | 0.756 | 0.675 | 0.326 | 0.121 | 0.064 |
| Animal 9, model | 0.591 | 0.562 | 0.522 | 0.338 | 0.126 | 0.052 |
| Animal 10, observed | 0.316 | 0.843 | 1.246 | 0.095 | 0.097 | 0.081 |
| Animal 10, model | 0.560 | 0.477 | 0.380 | 0.174 | 0.104 | 0.076 |

**Table S9. Apparent blood label decay rate ($h^{-1}$).** $-\Delta ln(y)/\Delta t$ between consecutive sampling times, on the measured scale (model with the assay background added).

#### The two-population model

The two-population variant carries two non-interconverting circulating populations, each a complete copy of the model with its own blood, vascular, and parenchymal compartments and its own rates, sharing only the untracked egress rate and the marrow production rate. A fitted share $f_A$ of production enters the first population. Every observable is the sum over the two, since an experimental sample cannot, of course, tell which population a cell belongs to. The one-population model is the special case $f_A = 0$ or 1, so the two are nested and the larger model must fit at least as well. The variant has 47 free parameters versus 26 for the one-population model (44 and 23 structural parameters, each plus three profiled error variances). It was fitted to each blood input on the same 94 observations as the one-population model, with the same prior on the marginated-to-circulating ratio, starting both from the one-population solution and cold (see Extended methods: Mathematical modeling, Sections 8 and 9).

The two-population variant improved $-2 \log L$ by 12.7–15.4 units for 21 additional parameters (**Table S5**). The Akaike criterion requires an improvement of more than 42 units for that many additional parameters and the Bayesian criterion more than 95.4, so both favor one population in every fit, by 26.6–29.3 and 80.0–82.7 units. A second population also does not describe the blood better: its blood residual is larger than that of the one-population model in the fits to Animals 8 and 9, and smaller by 0.004 in the fit to Animal 10.

The same conclusion holds with a labeling-efficiency parameter for Animal 4 and the corrected 5-minute window: the best two-population points found improved on one population by 23.0–31.1 units, again short of the 42 units the Akaike criterion requires.

A second population matters for one conclusion: it gives cells in the pulmonary vasculature a third exit, clearance, which the one-population model cannot express. In the two-population fit to Animal 8’s blood, the fast population carried 93% of the cells entering the lung, and 99% of these crossed into a parenchyma in which they died within a minute, so only 8% of all cells entering the lung returned to the blood. That fit is better than the one for one population by 14.1 units (**Table S5**). The first statement regarding the lung, that few entering cells cross into the parenchyma, holds in both structures in the sense that matters for the labels: flux-weighted over both populations, at most 0.06% of entering cells reached a parenchyma that holds cells for more than an hour in any of the three two-population fits. The second, that the remaining cells return to the blood, holds only under the one-population model.

#### Residence times from the labels

The residence times in this analysis come from the labels alone, by the argument set out in Extended methods: Mathematical modeling, Section 15, which is summarized here. An infused label marks only neutrophils that are in a vascular space at the moment of infusion, so an extravascular neutrophil carrying the label given 4 hours before necropsy crossed into the parenchyma within those 4 hours. At steady state, no more than a fraction $4\text{ h}/\tau$ of a compartment’s cells could have arrived within the last 4 hours, where $\tau$ is their mean residence time, because no more than four hours’ worth of inflow can arrive in four hours. The labeled share $s$ of the extravascular cells therefore bounds the residence time for any residence-time distribution:

$$\tau \le \frac{4\,\text{h}}{s}.$$

If cells leave at a constant rate, the time the cells that are present in a compartment have already spent there is exponentially distributed with mean $\tau$: each earlier cohort has been thinned by departures, a cohort that arrived $u$ hours ago surviving in the fraction $e^{-u/\tau}$. The share of cells that arrived within the last 4 hours is then $R = 1 - e^{-4\text{h}/\tau}$, for example 63% for $\tau = 4$ hours and 4.9% for $\tau = 80$ hours. Since the labeled share of the recruited cells lies between $L_{\min}$, the lowest labeled share of the recruiting source during the 4 hours, and 1, $L_{\min}R \le s \le R$, we get

$$-\frac{4\,\text{h}}{\ln(1 - s/L_{\min})} \le \tau \le -\frac{4\,\text{h}}{\ln(1 - s)}.$$

In general, with $L(t)$ the labeled share of the source $t$ hours after labeling, and $S(u)$ the probability that a cell is still present $u$ hours after arriving,

$$s = \frac{1}{\tau}\int_0^{4\,\text{h}} L\,(4\,\text{h} - u)\,S(u)\,du,$$

which for blood as the source, with $S(u) = e^{-u/\tau}$ and each animal’s measured $L(t)$, was solved numerically for $\tau$. For the liver, for example, $s = 64.3\%$ gives $\tau \leq 6.2$ hours for any distribution and, with $L_{\min} = 97.1\%$, $\tau = 3.7–3.9$ hours for a constant exit rate. The same reasoning bounds the share of extravascular cells that arrived within the window: $s \leq R \leq s/L_{\min}$.

We applied this to the 4-hour label of Animal 2 ($t_h = 4$ hours), with two candidate sources. The first is the organ’s own vascular pool, for which $L_{\min}$ is its 4-hour-labeled share at necropsy, assuming that share declines monotonically after labeling. The second is the blood, using the measured decay of each of the nine animals sampled at 4 hours, interpolated log-linearly. For this source, $\tau$ was found numerically, for a constant exit rate, by averaging the curve over the arrival times of the cells present at necropsy. **Table S10** presents the results.

| Organ | EV neutrophils with 4 h label | IV neutrophils with 4 h label | Entered within 4 h | $\tau$, constant exit rate, vascular source | $\tau$, constant exit rate, blood source | $\tau$, any distribution |
|---|---|---|---|---|---|---|
| Liver | 64.3% | 97.1% | 64–66% | 3.7–3.9 h | 0.56–2.4 h<br>(2 of 9 blood curves) | ≤6.2 h |
| Spleen | 77.7% | 91.5% | 78–85% | 2.1–2.7 h | NR<br>(at most 75.4%) | ≤5.1 h |
| Lung | 4.6% | 83.9% | 4.6–23% | 72–86 h | 37–71 h<br>(9 of 9 blood curves) | ≤88 h |

**Table S10. Extravascular residence from the 4-hour label (Animal 2).** Entered within 4 h: share of extravascular neutrophils that crossed the endothelium after the 4-hour label, between $s$ and $s/L_{\min}$ with the organ’s vascular pool as source. For the lung, the upper value is for blood as source, with $L_{\min}$ the lowest blood labeled share at 4 hours in any animal (20.1%), and it falls to 5.4% for the lung’s own vascular pool. Blood source: $\tau$ for each animal’s measured blood curve. NR = Not reachable, which indicates that no residence time reproduces the observed share with any of the nine blood curves, because the blood loses label too quickly. The share is not monotone in $\tau$, so one blood curve (Animal 15) gives two hepatic solutions, 0.56 and 1.28 hours. EV = Extravascular. IV = Intravascular.

Three conclusions follow from these estimates, together with two observations that do not fit them. In the liver and spleen, most extravascular neutrophils arrived within the preceding 4 hours, and the mean residence time is about 4 hours in the liver and 2–3 hours in the spleen under a constant exit rate (at most, 6.2 and 5.1 hours under any distribution). The extravascular cells of the spleen, and in all but two blood histories those of the liver, carry the 4-hour label at a share that blood could not supply, but that the organ’s vascular pool, still 91.5% and 97.1% labeled at necropsy, could. This suggests that extravasating cells are drawn from the organ’s marginated pool rather than directly from the passing blood. In the lung, at least 77% of extravascular neutrophils had entered the parenchyma more than 4 hours before necropsy, and the mean residence is 72 – 86 hours for recruitment from the lung’s vascular pool and 37 - 71 hours for recruitment directly from the blood (at most, 88 hours under any distribution). The two single-label animals agree in direction: 2.1% (24-hour label) and 5.1% (48-hour label) of extravascular lung neutrophils carried the label, small shares for labels that had been available for a day or two.

The first observation that does not fit is from the spleen data. In Animal 2, 7.07% of extravascular splenic neutrophils carried the 24-hour but not the 4-hour label, cells that were outside the vasculature 4 hours before necropsy and in the splenic parenchyma at necropsy. A well-mixed compartment with a 2 to 3-hour residence would retain few of them, unless they reached the spleen after a stay outside the circulation elsewhere. In Animal 3 (24 hours), 14.8% of extravascular splenic neutrophils carried the label, against 6.66% of intravascular splenic neutrophils and none of the extravascular hepatic ones. A minority of the splenic extravascular cells therefore stays much longer than the mean. These compartments are small (3.07% and 0.12% of splenic neutrophils), so event counts are needed for an interval. The spleen is also where antibody-coated cells would be captured, and in the open circulation of the red pulp a $5mIV^-$ cell may lie in the cords rather than outside the vasculature.

The second is in the marrow. In the same animal, 41% of extravascular marrow neutrophils carried the 4-hour label, which would mean that at least 41% of them had arrived from the vasculature within 4 hours. Yet in the two single-label animals only 0.10% and 0.24% of extravascular marrow neutrophils carried the label, and in Animal 4 (12 hours and 2 hours), whose 5mIV gate we do not use, the 2-hour label marked only 2.5% of all marrow neutrophils. Animal 2 also has the highest marrow intravascular share among the three animals stained with the same gate antibody (16.45%), so its marrow is unusual in two independent readouts. Its intravascular share is not used as a quantity either: if released cells leave through the sinusoids, both marrow compartments are fed by the same flux, so the intravascular share is a ratio of residence times in which the production rate cancels, and its 40-fold range across animals (0.42–16.45%) probably reflects blood retained in the harvested bone.

The intravascular pools can be read in the same way, but less reliably, because their source, the blood, exchanges with them. Of intravascular cells carrying the 4-hour label in Animal 2, those also carrying the 24-hour label were 15.0% in the liver, 10.8% in the spleen and 9.2% in the lung. A pool drawn at random from the circulation at the time of the 4-hour label would carry the 24-hour label at the blood’s share at that time. Interpolated between samples at 4 hours and 24 hours (or 12 hours and 24 hours), that share is 2.9–41% across the nine animals sampled then (log-linear interpolation), too variable for the comparison to stand on the data alone. The model reproduces this: it predicts 13.3–16.1% (liver), 13.3–16.0% (spleen) and 7.0–11.6% (lung), against 2.1–6.4% in its own blood at the time of the 4-hour label. These findings would argue for vascular pools that hold cells for hours and so reflect the circulation of some hours earlier.

#### The model results compared to the label-based reading

**Table S11** sets the readouts used in the main text beside the model’s predictions for the same experiment. These are fitted values, not independent predictions, but they show which features of the data the model reproduces.

| | | **Liver** | **Spleen** | **Lung** | **Marrow** |
|---|---|---|---|---|---|
| Extravascular share of the organ’s neutrophils | Data | 0.30% | 3.07% | 11.6% | 83.6% |
| | Model (3 fits) | 0.06–0.16% | 2.4–3.2% | 7.3–7.9% | 91.3–91.4% |
| Intravascular cells with neither label (entered circulation within 4 h) | Data | 2.7% | 8.0% | 16.1% | 32.7% |
| | Model | 16.7–21.8% | 18.2–23.0% | 26.9–30.9% | 37.3–39.8% |
| Extravascular cells with the 4 h label | Data | 64.3% | 77.7% | 4.6% | 41.3% |
| | Model | 63.5–64.2% | 75.3–76.5% | 1.2–1.3% | 6.4–14.0% |
| Intravascular cells with the 4 h label | Data | 97.1% | 91.5% | 83.9% | 67.1% |
| | Model | 78.2–83.3% | 76.6–81.4% | 69.1–73.1% | 60.2–62.7% |
| Of intravascular 4-h-labeled cells, share with the 24-h label | Data | 15.0% | 10.8% | 9.2% | 1.8% |
| | Model | 13.3–16.1% | 13.3–16.0% | 7.0–11.6% | 4.9–10.1% |

**Table S11. Label-based readouts vs model predictions for the same experiment.** Readouts from Animal 2 (24 hours and 4 hours SIVS) along with the corresponding model predictions.

The model reproduces the extravascular share of the spleen and the 4-hour-labeled share of extravascular hepatic and splenic cells almost exactly. It places the hepatic and pulmonary extravascular shares somewhat low (0.06–0.16% against 0.30%; 7.3–7.9% against 11.6%). It reproduces the direction, but not the size, of the deficit of newly released cells in the hepatic and splenic vascular pools: it predicts 17–23% against 2.7–8.0% observed, while its blood holds 54–80%. It underpredicts the 4-hour-labeled share of extravascular lung cells (1.2% against 4.6%), which is why its pulmonary parenchymal times (266–292 hours) are longer than the label-based value. It does not reproduce the marrow’s 4-hour value.

#### Interpretation of confidence intervals

Each confidence interval in **Table S6** comes from a profile: the quantity is held at a series of values, all other parameters are re-optimized at each, and the 95% confidence limits indicate where $-2 \log L$ rises 3.84 above the lowest value along the profile. Because the prior on the marginated-to-circulating ratio is part of the objective, these are, strictly, penalized-likelihood intervals. The prior contributes 0.01, 0.00 and 1.41 units at the three lowest points (1.43 at the fitted optimum of the third fit). The profiles found points 0.005, 0.016 and 0.023 units below the fitted optima, and these lowest points serve as the fitted point estimates. In the fit to Animal 9 the lowest point has a pass-through liver (extravasation probability 0.0057), whereas the fitted optimum, 0.016 units higher, sends 99.9% of entering cells across. That two such different livers fit equally well is the reason the hepatic probabilities are not reported as reliable fitting results.

Four kinds of limit are distinguished. A likelihood crossing is a limit where the profile rises through 3.84. A limit marked $^{\ddagger}$ is the largest or smallest probability the profile could reach: the end of the probability grid ($10^{-5}$ or $1 - 10^{-5}$) or, for extravasation probabilities near 1, the largest value the rate bounds allow, with the profile still below the threshold there. The interval is open at that end. A limit at the end of the time grid, 0.01 or 1000 hours ($^{\S}$), means the profile was still below the threshold there, so the interval is open at that end. A feasibility edge ($^{\dagger}$) is a value beyond which the pinned quantity can no longer be realized by the remaining rates. Thus, the true limit lies even further out. No profile has a second, detached region of acceptable solutions. Each fitted rate resting on a bound was displaced a decade beyond it. No reported quantity changed by more than 2.6%.

#### Sensitivity analyses and model modifications

##### *The 5-minute labeling window*

The fits count cells that enter the blood or a tissue vasculature during the 5 minutes between the 5mIV infusion and necropsy as $5mIV^{-}$. An antibody still present in plasma would label them, so they could arguably count as $5mIV^{+}$. Based on the model’s parameters, the corrected convention raises $-2 \log L$ by 7.2, 3.9 and 4.3 units; a local re-optimization recovers all but 0.59, 0.39 and 0.38. At the re-optimized points, the pulmonary extravasation and return probabilities change by less than 0.5%; the pulmonary parenchymal time by at most 0.6%; the hepatic and splenic dwell times by at most 3.4%; and the splenic parenchymal time by at most 5.4%. The hepatic parenchymal time, which the data bound only from above, moves from 1.4 - 1.5 hours at the lowest model points to 3.1 – 3.5 hours, closer to the label-based value of about 4 hours and within the range the profiles allow (in the fit to Animal 9 the profile’s upper limit is a feasibility edge at 3.16 hours).

##### *The 12-hour and 2-hour SIVS experiment*

Animal 4 enters the fits only as label compositions of whole tissues, pooled over the two 5mIV gates (see Extended methods: Mathematical modeling, Section 4). Its 5mIV label was a different antibody, which in the marrow marked 71% of neutrophils as intravascular, against 0.4–16.5% in the other three experiments, so its 5mIV gate fractions are not fitted.

In Animal 4, the most recent label marks fewer tissue neutrophils than the 4-hour label does in Animal 2: 62.7% against 97.0% in the liver; 60.1% against 91.1% in the spleen; 57.5% against 74.7% in the lung; and 2.5% against 45.6% in the marrow. A more recent label leaves fewer unlabeled newcomers, so kinetics alone cannot produce this inversion. The model fits this experiment worst (composition RMS 13.4–15.4 percentage points, against 3.8–10.8 for the other three). Allowing a labeling efficiency for that experiment, the probability that a cell in a vascular space at the time of either label acquires it, improves $-2 \log L$ by 50–63 units for one parameter, depending on the window convention, with an efficiency of about 0.6, but fits the blood decay less well (root-mean-square log residual 0.17, 0.46 and 0.33 in the fitted efficiency model, against 0.12, 0.11 and 0.13 for the standard model). With the labeling efficiency included, the pulmonary bounds become tighter: At most 0.27–0.36% of entering cells extravasate, and at least 99.65–99.74% return. The hepatic and splenic dwell times are 3.5–9.2 and 4.2–9.9 hours, within the standard model’s range, and the hepatic parenchymal time is bounded on both sides at 2.6–4.9 hours, which contains the label-based value. The pulmonary parenchymal time has a lower limit of 103–106 hours, above the 88 hours that the labels allow under any residence distribution. The splenic parenchymal time has upper limits of 1.2–3.2 hours, and that model’s spleen clears most of the cells it receives. The lung’s low extravasation probability and the hours-long hepatic and splenic dwell times hold in both models, whereas the parenchymal times and the hepatic and splenic fates change somewhat.

#### Where the model fails to reproduce the data

Intravascular label at 48 and 24 hours: At 48 hours, the intravascular cells of the lung, liver and spleen carry 7.6%, 8.9% and 13.0% of the label given 48 hours before necropsy, against 0.2–0.6%, 0.6–1.1% and 0.6–1.1% predicted from the blood of the three reference animals. At 24 hours, the discrepancy is in the other direction: 1.5%, 4.9% and 6.7% observed against 4.8–8.2%, 11.1–12.6% and 11.3–12.6% predicted.

Label compositions: Beyond Animal 4 and the readouts of **Table S11**, the largest residuals fall on the old-label fractions of the 48-hour and 24-hour experiments described in the first paragraph of this section.

Traffic and pool location: In all three fits, the hepatic and splenic entry rates are fitted to their lower bound, so the liver and spleen receive almost no blood traffic. The marginated pool sits in the pulmonary (and, in one fit, marrow) vasculature. The per-cell quantities of **Table S6** do not depend on the entry rates, and their profiles re-optimize every entry rate, but the model cannot give pool sizes or fluxes. In fits with a labeling-efficiency parameter, the marginated pool moved to the spleen at a cost of a few units. In the two-population fits, it moves to the liver. However, where neutrophils are held and cleared in bulk is not determined by these data.
